# Genome changes associated with endosymbiotic reduction in a diazotroph endosymbiont with free-living traits

**DOI:** 10.64898/2026.12.15.774002

**Authors:** Solene LY Moulin, Stefano Lometto, Sarah Frail, Matthew M. Mills, Angelicque E. White, Ellen Yeh

## Abstract

The stepwise adaptations that facilitate endosymbioses are poorly understood. The *Crocosphaera* group of nitrogen-fixing cyanobacteria is a unique model for studying endosymbiotic evolution. Within this lineage, obligate endosymbionts show reduced genomes, altered regulation of nitrogenase, and metabolic streamlining. Here, we isolated *Climacodium frauenfeldianum* containing intracellular *Crocosphaera* and cultured the cyanobacteria independent of its host indicating that the interaction is facultative. To compare with its obligate relatives, we sequenced the endosymbiont genome and measured nitrogenase activity. The *Climacodium* endosymbiont is closely related to free-living *C. watsonii*, shows no genome reduction, and preserves free-living traits such as photosynthesis and nighttime nitrogen fixation. Despite the absence of endosymbiotic reduction, the genome is markedly enriched for insertion sequences comprising 14.8% of the chromosome, one of the highest levels reported in this clade. Transposon insertion disrupted the nitrate assimilation pathway, the only metabolic change observed in related obligate endosymbionts that is shared with this facultative endosymbiont, indicating it may be one of the earliest adaptations favoring diazotrophic endosymbioses. Our findings show that insertion sequence expansion is an early genomic event that can precede endosymbiotic reduction and may serve to initiate reduction. The *Climacodium* endosymbiont fills an important gap in understanding the initial steps of endosymbioses.

## Introduction

Endosymbiosis is a powerful strategy for the rapid acquisition of complex metabolic functions (1). But how do endosymbioses evolve? Bacteria and other microbes may initially gain access to host cells as food or as pathogens. For most microbes, their intracellular residence will be transient before they are digested, are cleared as invaders, or cause lysis. A select few microbes may persist inside the host (2). Interactions that are initially facultative, with both partners maintaining the ability to live independently, may evolve over time into obligate partnerships (3). Indeed, in some hosts, endosymbionts function as permanent membrane compartments with specialized cellular functions, similar to organelles (4, 5). In these “final” states, endosymbionts show genome reduction, metabolic streamlining, and other highly derived traits (5). However, distinguishing the initial adaptations that established the interaction from those that evolved later is difficult in these obligate endosymbioses. While facultative interactions may never become obligate, all obligate endosymbioses are suspected to have once been facultative. Therefore, existing facultative endosymbionts may serve as intermediate models to reveal the stepwise transition in evolution from free-living bacteria to obligate endosymbionts.

Unicellular cyanobacteria in the genus *Crocosphaera* (formerly also *Cyanothece*) are valuable models for endosymbiotic evolution (6). These largely free-living diazotrophs have established at least three independent endosymbioses with algae (7–9). Two are functionally characterized: *UCYN-A* is found in the haptophyte *Braarudosphaera bigelowii* and was recently designated a nitrogen-fixing organelle, or nitroplast (10, 11); diazoplasts, formerly spheroid bodies, occur in all *Epithemia* species (12). Both are obligate, cannot survive outside their hosts, and show multiple derived traits. Free-living *Crocosphaera* fix nitrogen exclusively at night to protect nitrogenase from daytime photosynthetic oxygen (13). *UCYN-A* and diazoplasts have lost oxygenic photosynthesis and rely on host chloroplast photosynthesis (7, 14), fixing nitrogen concurrently during the day. Genome reduction is well underway: diazoplasts retain ∼30% of their closest free-living relative’s genes (14, 15), while *UCYN-A* retains just 22%. Metabolic functions are substantially reduced (14–16), including photosynthesis, key carbon-catabolic pathways, and nitrogen assimilation. These changes invite mechanistic hypotheses, but their order and importance in initiating or maintaining endosymbiosis remain unclear (7, 15, 17).

The third *Crocosphaera* endosymbiont is found in the chain-forming centric diatom *Climacodium frauenfeldianum* (8, 18), observed in environmental samples from oligotrophic oceans. Unlike *UCYN-A* and diazoplasts, the cyanobacterial endosymbiont of *C. frauenfeldianum* (ce*Cf*) retains photosynthetic pigments, indicating it performs photosynthesis and may exist in a free-living state (8, 18). ce*Cf* may represent a facultative stage within the continuum from free-living *Crocosphaera* to bona fide organelle (15, 18). Because cultures of *C. frauenfeldianum* were unavailable, we isolated it from environmental samples to characterize its genome and metabolic capacity.

## Results

### ce*Cf* interaction with its host is facultative

*C. frauenfeldianum* filaments were collected at Station ALOHA in the North Pacific Subtropical Gyre in July 2024 using a plankton net and immediately analyzed by light microscopy. *C. frauenfeldianum* grows as filaments composed of a variable number of cells, with the longest filament reaching 4 mm in length (Fig. 1). As filaments are likely to break during the sampling process, we cannot estimate their average length *in situ*. Each *C. frauenfeldianum* filament adopted a helical structure with a mean pitch of 1,431 µm comprising on average 20 cells (n = 10) (Fig. 1A). The mean width of each cell was 70 µm at the ends and 26 µm at the center (n = 20). The mean height of a cell was 130 µm (n = 20). The distance between two cells in the center of the filament was 44 µm (n = 20). Cells showed visible pigments in chloroplasts and within endosymbionts, with each containing an average of 13 ± 6 endosymbionts (n = 120 diatoms) (Fig. 1A). A few diatom cells were filled with endosymbionts that were too numerous to count accurately (Fig. 1B).

**Fig. 1.**
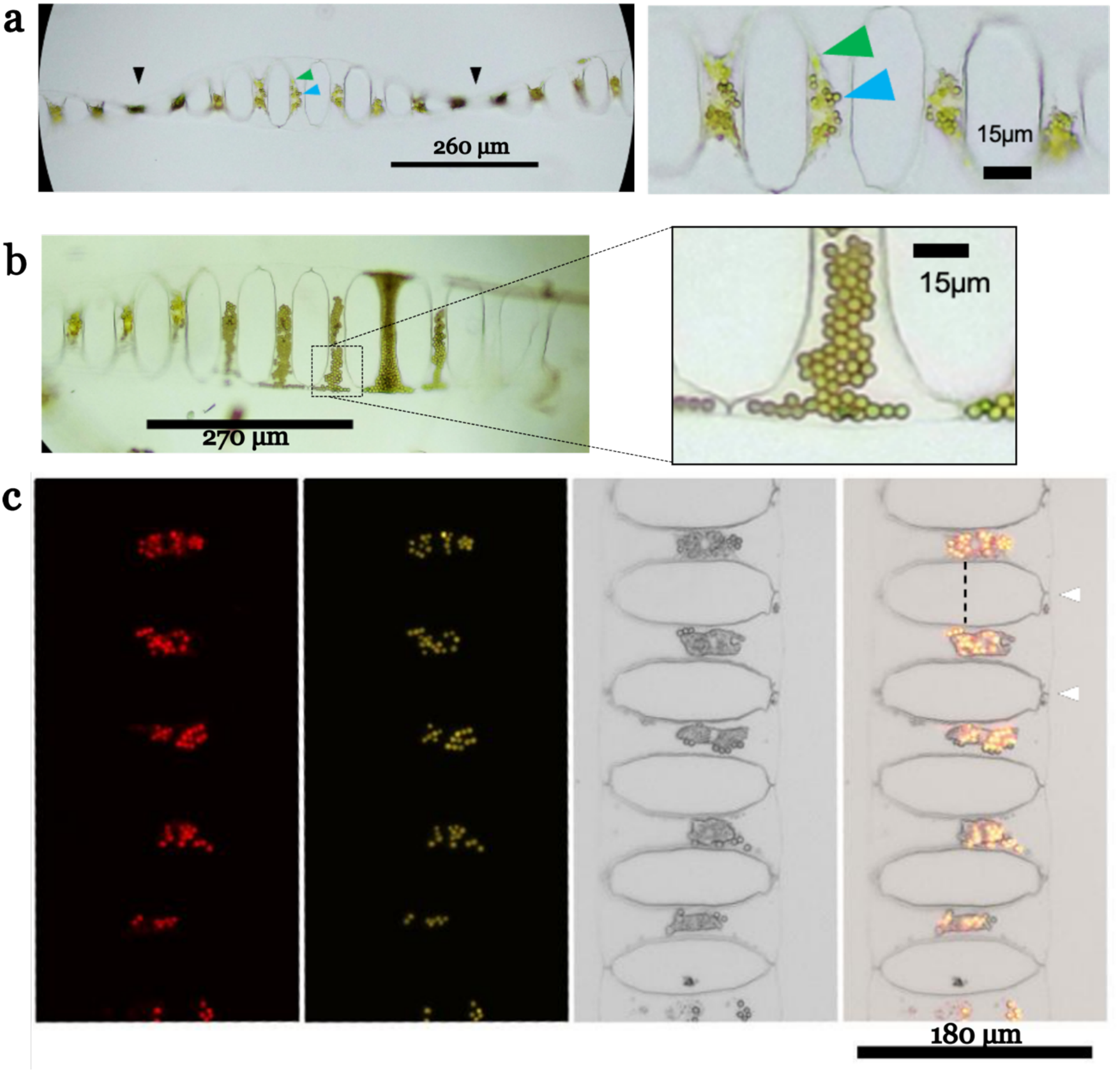
In situ observation of *Climacodium* filaments. (a) Micrograph of a helicoidal filament; black arrows mark half a turn, the blue arrow points to an endosymbiont and the green arrow to a chloroplast. Scale bar: 260 µm; inset: 15 µm. (b) Filament with diatom ghost cells filled with endosymbionts. Scale bar: 270 µm; inset: 15 µm. (c) Autofluorescence of chlorophyll (red; Cy5 filter, Ex 630/40 nm, Em 700/75 nm) and phycoerythrin (yellow; TRITC filter, Ex 530/40 nm, Em 605/70 nm), followed by brightfield and merged images. The dotted line marks the gap between two cells; white arrows indicate cell junctions. Scale bar: 180 µm.

In these cells, no host cell structures (chloroplast, nucleus) were observed, suggesting that the diatom was nonviable and the cyanobacteria were growing independently within a host cell “ghost”. Filaments exhibited chlorophyll-associated autofluorescence in host chloroplasts and endosymbionts, along with phycoerythrin fluorescence in the endosymbionts, consistent with the endosymbiont retaining photosynthesis (Fig. 1C).

After transport, isolated filaments with visible chloroplast fluorescence indicating viability were transferred to nitrogen-free f/2 medium, but no *Climacodium* cultures persisted beyond a few weeks. In contrast, cyanobacterial endosymbionts proliferated within host cells, emerged from disrupted frustules, and continued growing after repeated medium replacement and the disappearance of all visible host material, demonstrating that ce*Cf* can sustain a free-living state. Previous work (19) showed that *Climacodium* can be maintained in nitrogen-replete f/2 medium and eventually loses its endosymbionts, indicating that the diatom can also grow independently of the cyanobacterium in nutrient-rich conditions. Together, these observations support a facultative interaction with both partners capable of independent growth.

### ce*Cf* fixes nitrogen at night

Free-living *Crocosphaera* fix nitrogen exclusively at night and perform oxygenic photosynthesis during the day, temporally separating these processes to protect nitrogenase from oxygen (13, 20, 21). In contrast, obligate endosymbionts such as UCYN-A and diazoplasts have lost cyanobacterial photosynthesis (7, 14, 15) and perform nitrogen fixation during the day, concurrent with host chloroplast photosynthesis (22–24). This change means that *UCYN-A* and diazoplasts can utilize host photosynthate to fuel nitrogenase activity (7, 9, 24). ce*Cf* has retained photosynthesis, as evidenced by the presence of photosynthetic pigments, indicating the loss of photosynthesis occurs *after* the endosymbiotic interaction has been established and as part of ongoing endosymbiotic reduction. With the retention of cyanobacterial photosynthesis, ce*Cf* may also maintain nocturnal nitrogen fixation (13, 20, 21). On the other hand, the coupling of host photosynthesis to endosymbiont nitrogen fixation may be required for initiating the endosymbiotic interaction to meet the endosymbiont’s energy needs and the host’s nitrogen demand (7, 9, 23, 24). If so, ce*Cf* would show daytime nitrogen fixation similar to *UCYN-A* and diazoplasts.

To determine when ce*Cf* fixes nitrogen inside the host, we used stable isotope labelling during collection. Samples containing *Climacodium* were incubated with ^15^N_2_ and ^13^C-bicarbonate for either 12 h during the daytime, 12 h during the nighttime, or 24 h (night then day). Nitrogen and carbon fixation were assessed using nanoscale secondary ion mass spectrometry (nanoSIMS). Because primary ion beam pre-sputtering was uneven between the endosymbiont and host compartments, we could accurately measure only secondary ions from the endosymbiont compartment. As expected, carbon fixation rates calculated from ^13^C/^12^C enrichment were higher during the 12 h day period than during the 12 h night period (Fig. 2A), though we cannot determine if the fixed ^13^C-bicarbonate measured in the endosymbiont compartment is a result of cyanobacterial or host photosynthetic activity. Nitrogen fixation rates were calculated from ^15^N/^14^N enrichment and were low in the 12 h light period (Fig. 2B). Instead, cells incubated for 12 h in the dark incorporated about an order of magnitude more ^15^N than cells incubated in the light, suggesting that nitrogen fixation is restricted to the nighttime similar to free-living *Crocosphaera* (Fig. 2B). Overall, ce*Cf* does not show the altered diurnal nitrogen fixation activity observed in diazoplasts and *UCYN-A*. This result indicates that the altered regulation of nitrogen fixation is not necessary to initiate the endosymbiotic interaction and likely occurs after loss of photosynthesis in obligate endosymbionts.

**Fig. 2.**
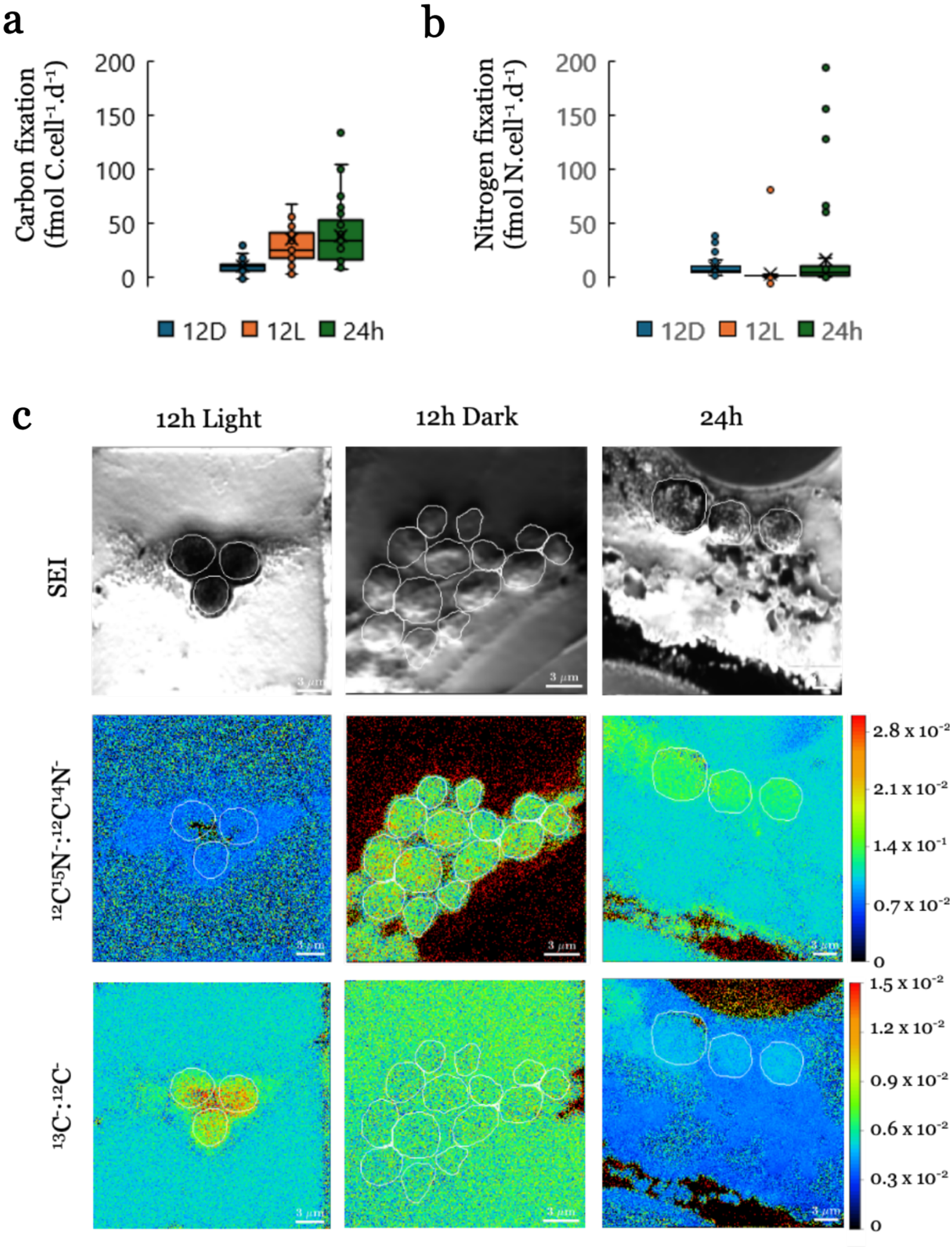
Single-cell nitrogen and carbon fixation activity of ce*Cf* across a diel cycle. Single-cell carbon fixation rates (fmol C cell⁻¹ d⁻¹) measured by ^13^C-bicarbonate stable isotope labelling (a) and nitrogen fixation rates (fmol N cell⁻¹ d⁻¹) measured by ^15^N₂ stable isotope labelling (b) in ce*Cf* cells from *Climacodium frauenfeldianum* filaments incubated for 12 h during the day, 12 h during the night, or 24 h (night followed by day). Representative nanoSIMS images of secondary electron image, ^15^N/^14^N ratio and ^13^C/^12^C ratio (c). Regions of interest corresponding to ce*Cf* and used for quantification are outlined in white. Here, d denotes days; 12 h Dark and 12 h Light denote the night and day incubations, respectively. Each point is one cell; boxes show the median and interquartile range, whiskers extend to the most extreme values within 1.5 × the interquartile range, and × marks the mean. n = 51, 63 and 50 cells (a) and 57, 63 and 57 cells (b) for 12D, 12L and 24h, from 27 nanoSIMS images acquired in three sessions

### ce*Cf* is closely related to *Crocosphaera watsonii*

To characterize the endosymbiont genome, we established host-free ce*Cf* cultures in nitrogen-depleted medium and sequenced cyanobacterial DNA. Hybrid Illumina–Nanopore assembly produced a single circular chromosome of 5.85 Mb (GenBank accession JCHONA000000000) with 37.46% GC content, values comparable to other sequenced *Crocosphaera* genomes (4.5–6.2 Mb; 37–38% GC; Table 1). The assembly contains 5,830 predicted coding sequences and shows high completeness (BUSCO score 97.9%), indicating that it is suitable for comparative analysis. To confirm that the assembled genome originated from the *Climacodium*-associated cyanobacteria, a single *Climacodium* filament containing cyanobacterial endosymbionts was isolated from a cryopreserved sample collected during the same cruise and sequenced. From this single filament, we recovered a near-complete 16S rRNA gene sequence (1,482 bp) identical to both 16S rRNA gene copies of the assembled genome. A partial *rbcL* gene of the diatom host, assembled from Bacillariophyta-classified reads of the filament and the surrounding filter material, grouped within the order *Lithodesmiales*, consistent with the taxonomic classification of *Climacodium* (19) (*SI Appendix*, Figs. S1 and S2 and Tables S1 and S2). Single filament sequencing of *Climacodium* therefore corroborates the origin of the assembled ce*Cf* genome from previously host-associated cyanobacteria.

**Table 1.**
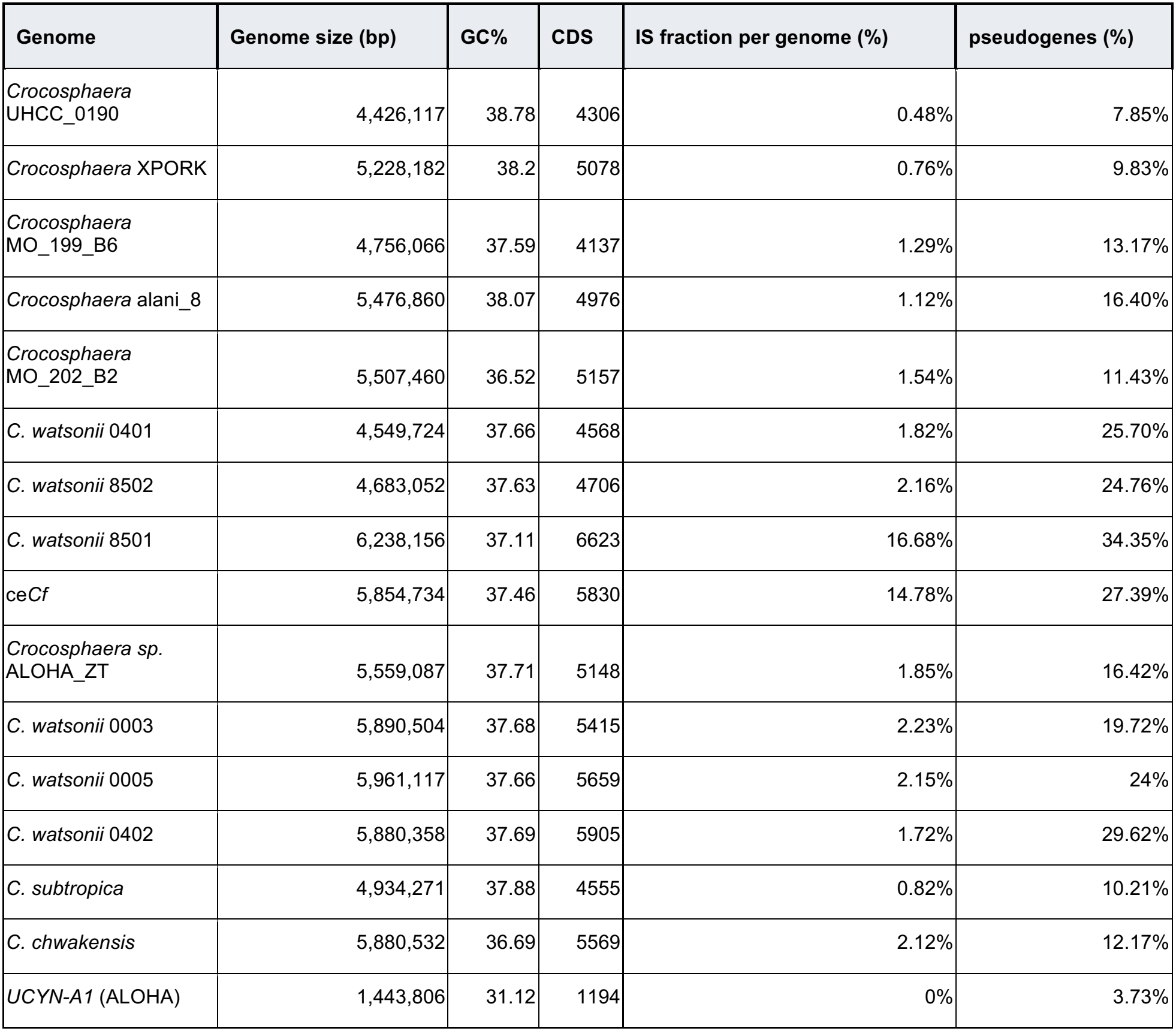
Genomic properties of ce*Cf* and related *Crocosphaera* spp. Genome size (bp), GC content (%), total number of predicted coding sequences (CDS), insertion sequence (IS) element fraction (% of total genome), and pseudogene content (%) are shown for ce*Cf*, free-living *Crocosphaera* strains, and the obligate endosymbiont *UCYN-A1*. For *Crocosphaera subtropica* the circular chromosome only (NC_010546.1) was included.

| **Genome** | **Genome size (bp)** | **GC%** | **CDS** | **IS fraction per genome (%)** | **pseudogenes (%)** |
|---|---|---|---|---|---|
| *Crocosphaera* UHCC_0190 | 4,426,117 | 38.78 | 4306 | 0.48% | 7.85% |
| *Crocosphaera* XPORK | 5,228,182 | 38.2 | 5078 | 0.76% | 9.83% |
| *Crocosphaera* MO_199_B6 | 4,756,066 | 37.59 | 4137 | 1.29% | 13.17% |
| *Crocosphaera* alani_8 | 5,476,860 | 38.07 | 4976 | 1.12% | 16.40% |
| *Crocosphaera* MO_202_B2 | 5,507,460 | 36.52 | 5157 | 1.54% | 11.43% |
| *C. watsonii* 0401 | 4,549,724 | 37.66 | 4568 | 1.82% | 25.70% |
| *C. watsonii* 8502 | 4,683,052 | 37.63 | 4706 | 2.16% | 24.76% |
| *C. watsonii* 8501 | 6,238,156 | 37.11 | 6623 | 16.68% | 34.35% |
| ce*Cf* | 5,854,734 | 37.46 | 5830 | 14.78% | 27.39% |
| *Crocosphaera sp.* ALOHA_ZT | 5,559,087 | 37.71 | 5148 | 1.85% | 16.42% |
| *C. watsonii* 0003 | 5,890,504 | 37.68 | 5415 | 2.23% | 19.72% |
| *C. watsonii* 0005 | 5,961,117 | 37.66 | 5659 | 2.15% | 24% |
| *C. watsonii* 0402 | 5,880,358 | 37.69 | 5905 | 1.72% | 29.62% |
| *C. subtropica* | 4,934,271 | 37.88 | 4555 | 0.82% | 10.21% |
| *C. chwakensis* | 5,880,532 | 36.69 | 5569 | 2.12% | 12.17% |
| *UCYN-A1* (ALOHA) | 1,443,806 | 31.12 | 1194 | 0% | 3.73% |

Previously, using nearly full-length 16S rRNA sequences, ce*Cf* was reported to form a distinct lineage most closely related to the nitrogen-fixing unicellular cyanobacterium *Cyanothece* sp. ATCC 51142 within the *Crocosphaera* taxa (8). A subsequent re-evaluation of that sequence reported 100% identity to *C. watsonii* WH8501 (18, 25). Our genomic and phylogenomic analyses resolve this discrepancy and refine the placement of ce*Cf*: Genome-wide taxonomic assignment placed ce*Cf* within the *Crocosphaera watsonii* clade, which comprises multiple, highly similar strains (Fig. 3A; refs. 26 and 27). To increase phylogenetic resolution, we constructed a core-gene tree including only *C. watsonii* genomes, which showed that ce*Cf* branches between the “large-cell” (WH0005, WH0003, WH0402) and “small-cell” (WH8501, WH8502, WH0401; refs. 26 and 27) lineages (Fig. 3B). By sequence identity, ce*Cf* is most similar to *C. watsonii* WH0401, with an average nucleotide identity (ANI) of approximately 99.0%, placing it well within current species boundaries for C. watsonii (28) (*SI Appendix*, Table S3). However, a Jaccard index based on shared orthologous groups indicated slightly higher similarity to WH8501 (Fig. 3C). Overall, both nucleotide and protein identity confirm that ce*Cf* is closely related to free-living *C. watsonii*.

**Fig. 3.**
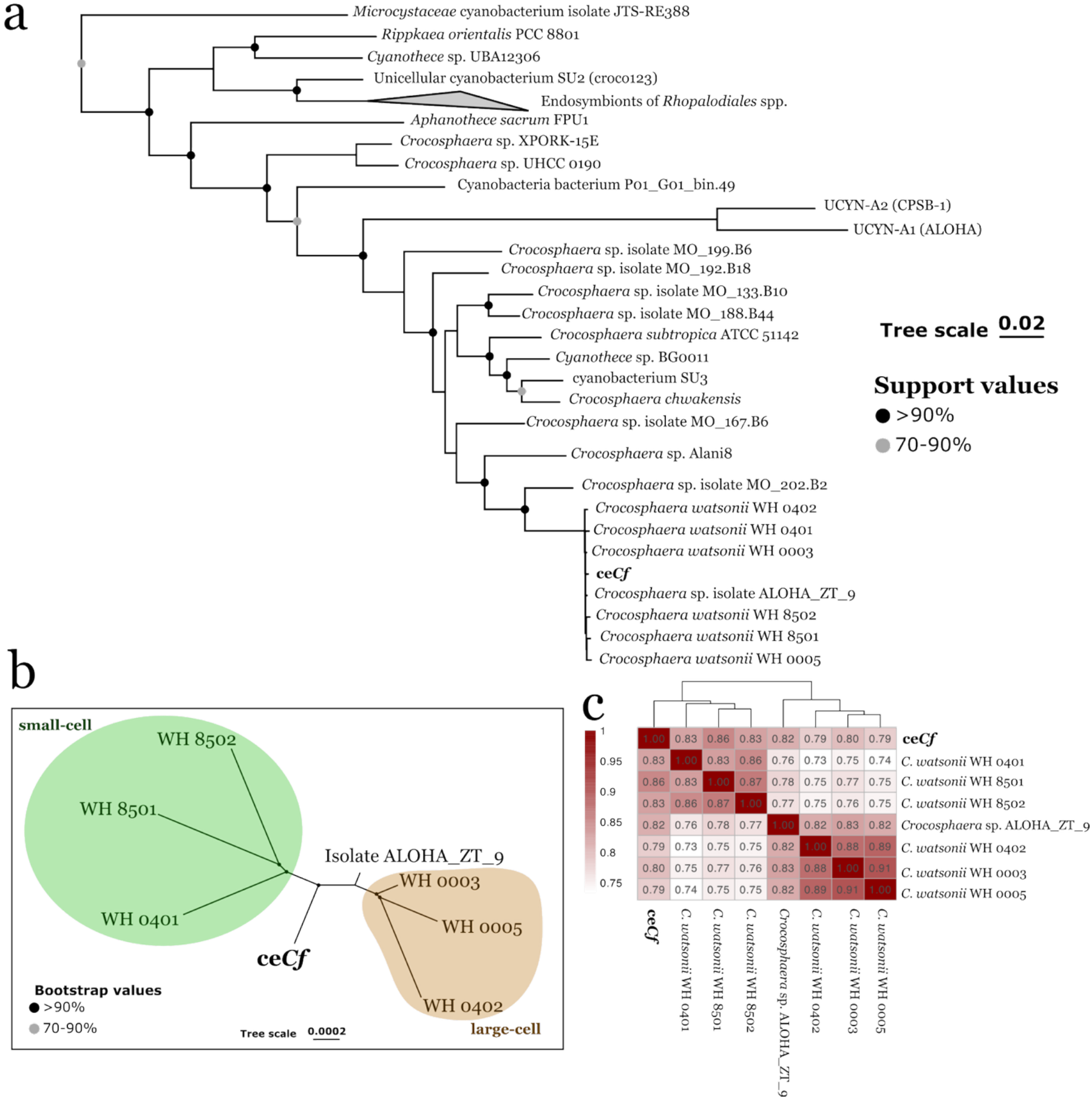
ce*Cf* is closely related to *Crocosphaera watsonii*. (a) GTDB-Tk placement of ceCf and other input genomes in the GTDB R226 reference tree, pruned to Crocosphaera and related cyanobacteria, showing ceCf clustering within the Crocosphaera watsonii clade. Node symbols show support values from the GTDB reference tree; nodes created by placing input genomes have none. Reference genomes are labelled with their NCBI names. (b) Core-genome phylogeny of *C. watsonii* strains highlighting the “small-cell” phenotype (green) and “large-cell” phenotype (brown). (c) Heatmap of pairwise Jaccard similarity of orthogroups in *C. watsonii* strains.

### ce*Cf* shows no genome reduction but is enriched for transposable elements

Endosymbiotic reduction entails progressive genome reduction, including gene loss (29, 30), pseudogene accumulation followed by deletion (31, 32), and mobile element restructuring (33–35). In some facultative endosymbionts, early-stage genome reduction is already detectable (36, 37). The ce*Cf* genome, however, contains a similar number of coding sequences as free-living strains (Table 1), indicating that broad genome reduction typical of obligate endosymbionts has not occurred. We used OrthoFinder to compare functional gene content of ce*Cf* with free-living *Crocosphaera* strains and obligate endosymbionts, *UCYN-A* and diazoplasts. As expected, *UCYN-A* and diazoplasts show enrichment in essential cellular functions (COG category J) and loss of broader metabolic capacity, consistent with metabolic specialization (Fig. 4A). In comparison, COG category assignments in ce*Cf* largely mirror the functional distribution of free-living strains, with no enrichment in essential functions (Fig. 4A).

**Fig. 4.**
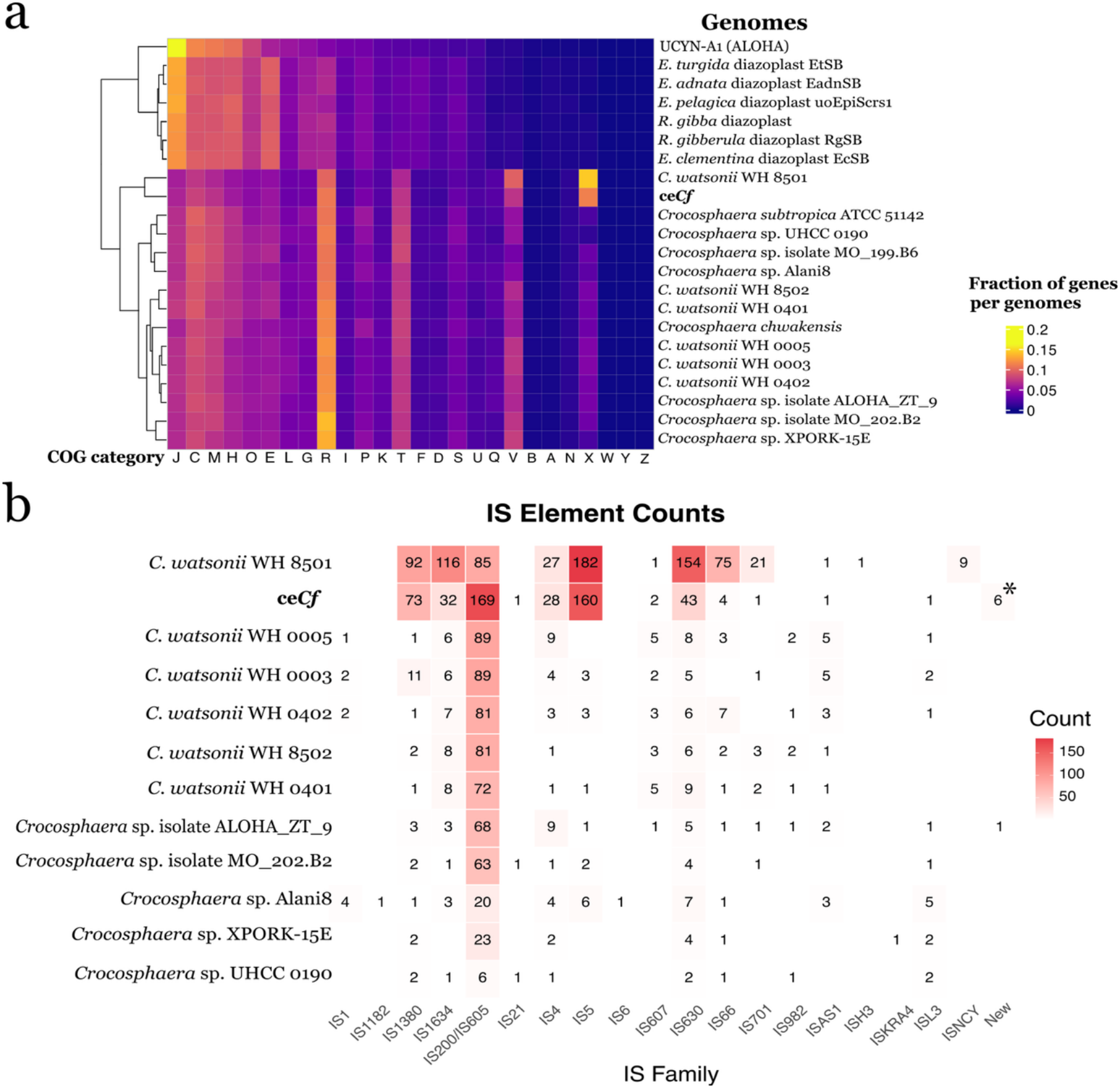
ce*Cf* shows no hallmarks of endosymbiotic genome reduction but is enriched for transposable elements. (a) Heatmap showing, for each genome, the fraction of genes assigned to orthogroups in different COG functional categories. *C. subtropica* ATCC 51142 is represented by its circular chromosome. (b) Heatmap of insertion sequence (IS) element copy number by family across *Crocosphaera* genomes. Six putative novel IS families identified in ce*Cf* (asterisk) were resolved by manual curation as partial fragments of the IS1380 family. The 22 genomes shown were analyses together with 11 additional proteomes used only for orthogroup inference (SI Appendix, Table S2)

Instead, ceCf is enriched in mobilome-related functions (COG category X; Fig. 4A), and mobilome genes make up most of the COG-classified ceCf genes in orthogroups with elevated copy number (217 of 304; 71%), indicating that gene-family expansion in ceCf is dominated by transposable elements.

Pseudogene content provides a complementary indicator of genome reduction. During transitions to intracellularity, population bottlenecks and reduced effective population size can weaken purifying selection, allowing mildly deleterious mutations to accumulate (38). Gene inactivation can consequently lead to pseudogene accumulation before deletion removes inactivated genes (31, 32, 39). Free-living *C. watsonii* strains harbor 19.7–34.4% pseudogenes, whereas *UCYN-A*1 have <5%, reflecting their streamlined genomes. ce*Cf* has a pseudogene fraction of 27.4%, within the free-living range. Its pseudogenes are enriched for transposase-related functions and COG category X (mobilome) (*SI Appendix*, Figs. S3 and S4), consistent with pseudogenization largely reflecting mobile element turnover. Thus, ce*Cf* shows no excess pseudogenization indicative of incipient genome reduction relative to free-living *C. watsonii*.

The dominant genomic signature distinguishing ce*Cf* from most *C. watsonii* strains is elevated insertion sequence (IS) content. IS elements account for 14.8% of the ce*Cf* chromosome, second only to WH8501 (16.7%) and substantially higher than the clade average of 1.6% (Fig. 4B, Table 1). Several comparator genomes are fragmented drafts, in which unresolved repetitive sequences may cause IS abundance to be underestimated (26, 40). Initial annotation suggested six novel IS families, but manual curation against the ISfinder database resolved these as fragmented or divergent IS1380 members, indicating extensive *in situ* diversification rather than recent horizontal acquisitions. Many copies are truncated, but some retain intact transposase reading frames and are potentially active. Taken together, gene content, pseudogene profiles, and IS distributions indicate that ce*Cf* occupies a state of pronounced TE-driven genomic instability absent any genome reduction typical of obligate endosymbionts.

### ce*Cf* retains photosynthesis and carbon metabolism but shows IS-driven loss of nitrate assimilation

To compare the metabolic potential of ce*Cf* with that of free-living *Crocosphaera* and obligate endosymbionts, we profiled 235 KEGG modules across 12 pathway categories using anvi’o (Fig. 5A and *SI Appendix*, Fig. S5). Unlike the extensively reduced repertoires of *UCYN-A* and diazoplasts, ce*Cf* broadly retained the module repertoire detected in *C. watsonii*, indicating a broadly complete metabolism resembling free-living relatives. Consistent with its phylogenetic placement between small- and large-cell lineages, ce*Cf* encoded the enediyne synthase found in large-cell *C. watsonii* strains, but retained only the partial dTDP-L-rhamnose pathway configuration observed in small-cell strains (*SI Appendix*, Fig. S6). As broad metabolic streamlining has not yet occurred in ce*Cf*, we examined specific KEGG modules for photosynthesis, central carbon metabolism, energy metabolism, and amino acid biosynthesis to identify early gene loss in these pathways. In this survey, nitrate assimilation (KEGG module M00531) stood out as a conspicuous exception in an otherwise conserved metabolic landscape (Fig. 5B).

**Fig. 5.**
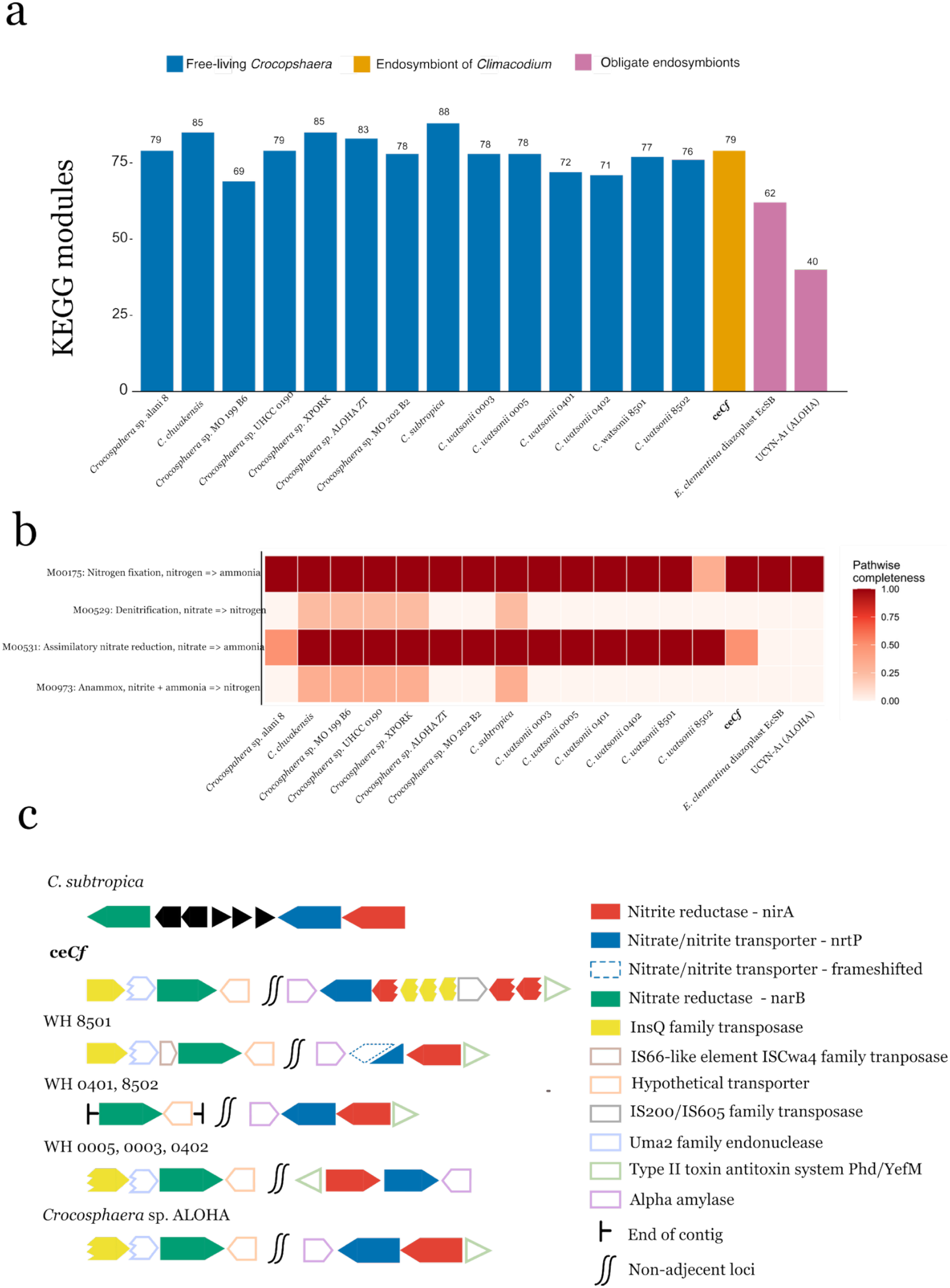
Transposon-driven disruption of nitrate/nitrite assimilation in an otherwise metabolically intact ce*Cf*. (a) Number of complete KEGG modules present in free-living *Crocosphaera* spp. (blue), ce*Cf* (orange), and obligate endosymbionts (pink). (b) Pathwise completeness of KEGG modules for nitrogen fixation (M00175), denitrification (M00529), assimilatory nitrate reduction (M00531), and anammox (M00973). (c) Gene neighborhood organization of nitrate reductase (*narB*), nitrite reductase (*nirA*), and nitrate/nitrite transporter (*nrtP*) across representative *Crocosphaera* genomes, showing that the ce*Cf* nitrite reductase locus is disrupted by insertions of transposable elements (yellow/grey arrows) and that WH 8501 carries a frameshifted *nrtP* gene (dashed arrow). Jagged lines indicate truncated or partially reconstructed genes.

Nitrate assimilation requires three steps: import via the nitrate transporter NrtP, reduction to nitrite by nitrate reductase NarB, and further reduction to ammonium by nitrite reductase NirA. In cyanobacteria, nitrate-assimilation genes often occur in clusters under NtcA-dependent transcriptional control, but gene organization varies among lineages; in C. subtropica ATCC 51142 (formerly Cyanothece sp. ATCC 51142), narB is separated from the nirA–nrtP transcription unit (41). In the C. watsonii genomes examined here, narB is also located separately from nirA and nrtP. In ce*Cf*, the locus is further destabilized: *nrtP* remains intact, but *nirA* is fragmented into three segments annotated as sulfide reductase-like or hypothetical proteins by three InsQ insertions and one IS200/IS605-type element. The *narB*-like gene has been relocated to a distant chromosomal position in opposite orientation and is flanked by a complete InsQ transposase and a disrupted Uma2 endonuclease. A similar configuration occurs in *C. watsonii* WH8501, where *nirA* remains intact but the downstream *nrtP* is frameshifted; although no InsQ insertions occur within the *nirA–nrtP* region, the same intact InsQ element precedes the Uma2 pseudogene and *narB*-like gene, accompanied by an IS66-like (ISCwa4) transposase, closely paralleling the rearrangements seen in ce*Cf*. In both ce*Cf* and WH8501, InsQ copies flanking this region retain intact transposase reading frames, in contrast to the predominantly truncated IS elements in other *C. watsonii* genomes, suggesting ongoing IS-mediated restructuring of nitrate-assimilation loci in these lineages (Fig. 5C).

These features point to transposon-mediated remodeling of the nitrate-assimilation loci, including *nirA* fragmentation and rearrangement of the *narB*-like locus. Such IS-associated disruption parallels genome erosion in other host-associated cyanobacteria, including loss or inactivation of functions that are dispensable within the host (35, 39). Canonical nitrogen regulators (NtcA, NtcB, PII, PipX) and their upstream motifs remain intact in ce*Cf*, consistent with retention of the genetic components of global nitrogen regulation. Taken together, the data support attenuation of canonical nitrate assimilation rather than collapse of nitrogen metabolism, consistent with ce*Cf*’s capacity for autonomous growth and retention of a full nitrogenase operon and GS/GOGAT pathway. More broadly, this locus-level disruption provides direct evidence that the expanded IS complement in ce*Cf* has contributed to genome restructuring with functional consequences.

## Discussion

Transitions from free-living bacteria to obligate endosymbiotic organelles remain poorly understood because early stages are rarely captured in living systems. Independent *Crocosphaera* associations with *B. bigelowii*, *Epithemia* spp. and *C. frauenfeldianum* span diverse host–symbiont interactions. Whether ce*Cf* is progressing toward obligacy or remains stably facultative, comparison with its free-living and obligate relatives illuminates early adaptations and stepwise endosymbiotic reduction.

### A facultative interaction dependent on metabolic traits of free-living Crocosphaera

ce*Cf* preserves free-living traits such as photosynthesis and nighttime nitrogen fixation. *Climacodium* must therefore exploit pre-existing cyanobacterial physiology for the acquisition of fixed nitrogen from ce*Cf*, which is presumed to be the primary host benefit (25). Benefits to ce*Cf* are less clear: *UCYN-A* and diazoplasts both exchange nitrogen for carbon energy as obligate endosymbionts. However, utilization of host-derived sugars requires substantial changes in carbon metabolism that have not occurred in ce*Cf*, which retains photosynthetic capacity. We also detected no genetic changes enabling sugar uptake and utilization. Instead, in this facultative interaction, the host may supply another limiting nutrient, such as iron which is also scarce in oligotrophic waters (42, 43). Photosynthesis and nitrogen fixation both require substantial iron (44–46). Nitrogen-for-iron exchange could offer an immediate benefit to both partners before endosymbiotic reduction has occurred. Alternatively, host association may protect ce*Cf* from grazers, as proposed for other cyanobacterial symbioses (47). Overall, our findings indicate the selection forces that initiate an endosymbiosis may not be the same as those in play post-reduction.

### Transposable elements as an early genomic signature of endosymbiont evolution

The most striking genomic feature of ce*Cf* is elevated IS content without accompanying genome reduction or an increased pseudogene fraction. This contrasts with the frequent association of IS expansion with recent host restriction and loss of a free-living stage (48). In diatom–*Richelia* associations, facultative epibionts resemble free-living relatives, whereas obligate periplasmic symbionts retain large genomes but show increased IS and pseudogene content. IS and pseudogene content are low again in obligate endobionts that are fully intracellular and have significantly smaller genomes, suggesting their removal during genome reduction (35). These patterns motivated the hypothesis that host dependence facilitates IS expansion, pseudogenization and gene loss (35). However, IS expansion and genome erosion can precede host restriction in other facultative endosymbionts (36, 49). ce*Cf*, with elevated IS content but no accompanying increase in pseudogenes or broad gene loss, provides an additional comparative state consistent with IS proliferation preceding genome reduction. IS expansion may therefore create a permissive background for host dependence rather than arise solely as its consequence.

Curiously, *C. watsonii* WH8501 also has elevated IS content, including full-length transposase genes under positive selection (50), and an unusually narrow growth-temperature range (26, 27). IS expansion in WH8501 may be related to increased genomic plasticity during ecological transitions (51, 52). Alternatively, though WH8501 has no documented symbiotic history, it may have an unrecognized host-associated state.

### Nitrate assimilation loss: free-living adaptation or consequence of endosymbiosis?

Despite its expanded IS complement, the only pathway identified as disrupted by transposon insertion in the pathways examined in ce*Cf* was nitrate assimilation.

Photosynthesis, central carbon metabolism, GS/GOGAT assimilation and the nitrogenase operon remain intact. Nitrate-assimilation loss is shared with *UCYN-A* and diazoplasts (14, 15) and may be an early adaptation favoring endosymbiosis. Across *Richelia* associations, nitrate-assimilation genes show progressive loss with host integration (35, 53). This convergence suggests that attenuated nitrate assimilation could favor nitrogen fixation and potentially nitrogen transfer to hosts. Unfortunately, nitrate utilization could not be tested before ce*Cf* cultures declined.

Nitrate-assimilation disruption may have preceded host association. The *nrtP* frameshift in WH8501 indicates independent disruption within this clade, and WH8501 reportedly relies predominantly on nitrogen fixation even when nitrate is abundant (54). In nitrate-poor waters, selection to maintain nitrate-assimilation capacity may be weak. ce*Cf* and WH8501 could therefore represent a “primed” state arising in free-living populations and subsequently reinforced by endosymbiosis. Repeated loss of nitrate—and often nitrite—assimilation in free-living *Prochlorococcus* points toward environmental selection for this phenotype (55, 56).

Broader sampling of *nirA* integrity across nitrate-stratified water columns could clarify the relevant selection pressures and distinguish ecological selection from changes associated with host integration. Combined with other predisposing *Crocosphaera* traits, nitrate-assimilation loss may have favored the selection of multiple independent endosymbionts in this lineage.

### Ecological selection for Crocosphaera endosymbioses

Ecological context also shapes these trajectories. Free-living *Crocosphaera* are widespread in oligotrophic gyres (57), and all three endosymbiotic associations occur in oligotrophic, nitrogen-limited waters (8, 9, 58), where diazotrophy could favor repeated recruitment as symbionts (7). Heterogeneous nitrogen fixation within free-living *Crocosphaera* populations may reduce energetic costs (59), while *UCYN-B*-dominated field incubations transferred up to 15 ± 3% of fixed nitrogen to surrounding nondiazotrophic plankton within 48 h (60). Nitrogen release may therefore facilitate microalgal associations that are more common and dynamic than recognized. ALOHA_ZT, found like ce*Cf* at Station ALOHA in the oligotrophic NPSG and phylogenetically close to it (Fig. 3B), raises the possibility that multiple local strains possess traits for facultative host association.

The natural prevalence and persistence of the association remain unresolved. Australian coastal records and the Atlas of Living Australia suggest that some Southern Hemisphere *Climacodium* may lack endosymbionts, but fluorescence confirmation is needed. Failure to recover *Climacodium* at Station ALOHA in September 2025 after its detection in July 2024 is consistent with regional diazotroph seasonality (61). Spatial and temporal sampling combining fluorescence microscopy w*i*th paired host *rbcL* and symbiont *nifH* markers could resolve association dynamics. The context dependence of ce*Cf*-host association is also observed in laboratory cultures: in nitrogen-replete conditions, ce*Cf* was preferentially lost from the host (19), whereas in nitrogen-deficient cultures, the host was lost. The association is highly dependent on ecological niche and dynamic environmental conditions, a characteristic of facultative rather than obligate symbioses.

## Materials and Methods

### Sampling, isolation, and culture

*Climacodium frauenfeldianum* filaments were collected by surface net tow (53 µm mesh, 10 µm cod end) at Station ALOHA (22.75°N, 158°W) during Hawaii Ocean Time-series cruise 351 (15–21 July 2024), hand-picked with capillary tubes, rinsed in filter-sterilized seawater, and maintained in nitrogen-free seawater-based f/2 medium at 25 °C under continuous illumination (30 µmol photons m^−2^ s^−1^).

### Sequencing, assembly, and annotation

DNA from host-free, non-axenic ce*Cf* cultures was sequenced on an Illumina NextSeq 2000 (2 × 150 bp) and an Oxford Nanopore MinION (R10.4.1). Reads were quality-filtered (fastp (62), NanoPlot (63)), assembled with Flye (64) in metagenome mode, and contigs taxonomically assigned with DIAMOND blastx (65). After mapping with minimap2 (66) and Bowtie 2 (67), cyanobacterial contigs were identified in coverage–GC space with BlobTools (68); the reads mapping to them were subset with SAMtools (69) and reassembled with Unicycler (70) into the final assembly, a single circular chromosome (GenBank accession JCHONA000000000; BioSample SAMN64545649), which was annotated with Prokka (71) and screened for pseudogenes with Pseudofinder (72).

Additional contigs that could not be placed relative to the chromosome or assigned to ceCf (a 533-kb linear contig and two circular plasmid-like contigs) were excluded from all analyses (*SI Appendix*, Supplementary Methods and Table S4). DNA from a single frozen filament (CE; whole-genome amplified) and from the remaining filter material (LF) was sequenced on an Illumina NovaSeq. CE reads were assembled with metaSPAdes (73), and rRNA genes were located with Barrnap (74) (https://github.com/tseemann/barrnap); for the host, reads from both libraries classified as Bacillariophyta by Kraken 2 (75) were pooled and co-assembled. The CE and diatom-only CE + LF assemblies were evaluated with QUAST (76). Host RbcL and endosymbiont 16S rRNA alignments (MUSCLE v5 (77), trimmed with ClipKIT (78)) were analyzed by maximum likelihood in IQ-TREE 3 (79) with ModelFinder (80); the RbcL tree was rooted on red-algal and red-plastid outgroup sequences.

### Single-cell nitrogen and carbon fixation

*Climacodium*-enriched seawater was incubated in 4.4 L bottles amended with ^15^N-enriched seawater (4.7 atom% ^15^N in N₂) and ^13^C-bicarbonate (10 atom%) for 12 h night, 12 h day, or 24 h, alongside bicarbonate-amended controls. Cells collected on 30 µm polycarbonate filters were fixed in 4% paraformaldehyde, mounted on Au/Pd-coated filters and imaged on a Cameca NanoSIMS 50L under a Cs⁺ primary beam. Per-cell N₂ and C fixation rates (fmol N or C cell⁻¹ d⁻¹) were derived from isotope enrichment, substrate enrichment (81), and biomass from biovolume (82) and C:N estimates (83).

### Comparative and phylogenomic analyses

Genome completeness was assessed with BUSCO v5.8.2 (cyanobacteriota_odb12; ref. 84), orthogroups across 33 Prokka-annotated proteomes of *Crocosphaera* and related unicellular cyanobacteria, UCYN-A1 and diatom diazoplasts with OrthoFinder v2.5.5 (85), and taxonomic placement with GTDB-Tk v2 (86). The marker-gene phylogeny (Fig. 3A) is the GTDB-Tk placement tree pruned to *Crocosphaera* and related cyanobacteria, and the *C. watsonii* core-genome phylogeny (Fig. 3B) was reconstructed in IQ-TREE 3 from an anvi’o pangenome alignment (87); metabolic potential was reconstructed in anvi’o (88) from KEGG modules (89). Because predicted pseudogenes frequently carried disrupted reading frames, their coding regions were inferred with eggNOG-mapper (90) and translated with Biopython (91) under genetic code 11. The resulting sequences and protein sequences from OrthoFinder orthogroups were assigned to COG categories (92) with COGclassifier (93), collapsing same-locus pseudogene fragments. Insertion sequences were detected with ISEScan v1.7.3 (94) and validated against ISfinder (95).

Detailed protocols and parameters are provided in *SI Appendix*, Supplementary Methods, and reference-genome accessions are listed in *SI Appendix*, Tables S1 and S2.

## Data, Materials, and Software Availability

Raw sequencing reads have been deposited in the NCBI Sequence Read Archive under BioProject PRJNA1552751. Reads from the single-filament sample (CE; BioSample SAMN64539710) and remaining filter material (LF; BioSample SAMN64601698) have run accessions SRR41462833 and SRR41495574, respectively. Illumina and Oxford Nanopore reads from cultured ceCf (BioSample SAMN64539699) have run accessions SRR41461622 and SRR41461621, respectively.

The filament-derived ceCf 16S rRNA sequence has GenBank accession QB274565. The host rbcL sequence has accession QB281643 and remains under GenBank processing at the time of submission. The ceCf genome assembly has been deposited at DDBJ/ENA/GenBank under the accession JCHONA000000000 (BioProject PRJNA1552751; BioSample SAMN64545649). The study-specific Prokka annotation, supporting assemblies, alignments, phylogenetic trees, comparative-genomic outputs, microscopy and NanoSIMS source data, and numerical data underlying the figures and tables will be made publicly available in Zenodo upon publication of this article (reserved DOI: 10.5281/zenodo.24119690).

Custom scripts used for data processing, comparative-genomic analyses, and figure generation, together with documentation and software requirements, will be made publicly available in the same Zenodo record upon publication of this article (reserved DOI: 10.5281/zenodo.24119690).

## Author contributions

S.L.Y.M.: conceptualization, field sampling, culturing, morphological characterization, nanoSIMS incubation experiments, writing. S.L.: DNA extraction, single-filament and filter sequencing, genomic and phylogenomic analyses, writing. S.F.: DNA extraction, genome assembly and annotation, field sampling. M.M.M.: nanoSIMS data acquisition and analysis. A.E.W.: resources (Station ALOHA sampling cruise). E.Y.: conceptualization, supervision, funding acquisition, manuscript revision.

