## Supplementary information for "Genome changes associated with endosymbiotic reduction in a diazotroph endosymbiont with free-living traits"

[2]Corresponding author: Ellen Yeh. Email: ellenyeh@stanford.edu


**This PDF file includes:**

Supplementary Methods

Figures S1 to S6

Tables S1 to S4

SI References

### Supplementary Methods

#### Cell collection and isolation

Samples were collected at Station ALOHA as part of Hawaii Ocean Time-series (HOT) cruise 351, 15–21 July 2024. Tows were performed with a handheld plankton net of 53 µm mesh size fitted with a 10 µm cod end. After a 10 min surface tow, collected plankton were transferred to seawater and observed under a stereo or epifluorescence microscope. *Climacodium* filaments were hand-picked with capillary tubes and successively transferred into droplets of filter-sterilized seawater to rinse off other plankton. When clean, filaments were transferred to a 24-well plate into 1 mL of filter-sterilized, seawater-based f/2 medium with no nitrogen source.

#### Culture conditions

Cultures were maintained in nitrogen-free, seawater-based f/2 medium at 25 °C under continuous illumination (30 µmol photons $m^{-2}$ $s^{-1}$) in 24-well plates, with media refreshed every other week.

#### DNA extraction

Protocol was adapted from (1). Between 10–50 million cells were collected and transferred to a Tissue Disruptor Tube provided in the Qiagen DNeasy Plant Pro Kit (69206) with tungsten carbide beads removed. Cells were pelleted at 1800 × g, all media was removed and the tissue disruptor bead added back. The sample was flash frozen for 30 s, then placed in a Scientific Industries Disruptor Genie (SI-DD38) at 1800 rpm for 1 min, three times. Next, 1 g of sterile zirconia silica beads (11079101z), 400 µL of Tris-EDTA pH 8 (10 mM Tris, 1 mM EDTA), and 400 µL of Tris-buffered phenol (15596026) were added and the mixture was disrupted again at 1800 rpm for 1 min. After centrifuging at 21,600 × g for 10 min at 20 °C, the upper aqueous phase was transferred to a new tube. 4 µL of RNase A was added (T3018L) and the tube was incubated at 37 °C for 15 min. 130 µL of Qiagen P3 was added and the tube was centrifuged at 21,600 × g for 5 min. The supernatant was collected and the total volume measured. 1.5 volumes of Qiagen buffer AW1 was added and the mix was loaded onto Qiagen DNeasy Plant Mini columns. Wash and elution steps were performed as described in the Qiagen DNeasy Plant Pro Kit.

#### Sequencing of the *C. frauenfeldianum* endosymbiont

Isolated ceCf DNA was sequenced using both Illumina NextSeq 2000 (2 × 150 bp) and Oxford Nanopore MinION (R10.4.1 flow cell). Illumina libraries were prepared with the NEBNext Ultra II FS DNA Library Prep Kit (E7805), using a 20-minute fragmentation step to target 150–250 bp inserts and dual indexing with NEBNext Multiplex Oligos (E7600S). Library concentrations and fragment sizes were assessed by Qubit dsDNA High Sensitivity (Q32851) assays and Agilent Bioanalyzer High-Sensitivity DNA chips, yielding mean insert sizes of ~400 bp. Nanopore libraries were prepared with the SQK-LSK114 ligation kit following the manufacturer's protocol and loaded onto primed high-accuracy flow cells at ~9 fmol of ~5 kb DNA; sequencing proceeded until pore occupancy declined, ~3 days.

#### *C. frauenfeldianum* endosymbiont genome assembly and annotation

Illumina reads were trimmed and quality-filtered with fastp (--qualified_quality_phred 20, --unqualified_percent_limit 20; ref. 2). Nanopore data were basecalled with dorado (dna_r10.4.1_e8.2_400bps_sup@v5.0.0) (https://github.com/nanoporetech/dorado) and summarized with NanoPlot (3). Because the host-free cultures were not axenic, a meta-assembly was first generated with flye v2.9.5-b1801 (--meta --iterations 4 --scaffold --nano-hq; ref. 4), and contigs were queried against the NCBI nr database using diamond blastx (--max-target-seqs 1 --evalue 1e-5; ref. 5) to infer taxonomic identity. Nanopore and Illumina reads were mapped back to the assembly using minimap2 (-ax map-ont; ref. 6) and bowtie2 (--very-sensitive-local; ref. 7), respectively, and coverage and GC content were visualized with blobtools (8) to identify the cluster of high-coverage (mostly >200×), ~37% GC cyanobacterial contigs. Contigs were then selected on coverage and GC content in the BlobTools plots (217 contigs, 6.97 Mb, 96% of their total length assigned to Cyanobacteriota).

Short and long reads mapping to these contigs were subset with samtools (9) and assembled with unicycler v0.5.1 (10). The ceCf chromosome was assembled as a single circular contig of 5,854,734 bp (37.46% GC) containing 16S and *nifH* sequences identical to published ceCf markers; this chromosome is the assembly used in all analyses. Mapping all culture reads to the complete Unicycler assembly with minimap2 v2.31 (6) (-ax map-ont for Nanopore, -ax sr for Illumina) and samtools v1.25 (9) (coverage) gave mean depths of 1,567× (Nanopore) and 963× (Illumina), with each read set covering 100% of the chromosome. Besides the chromosome, the Unicycler assembly contained a 533-kb linear contig, two circular contigs of 41.4 and 18.3 kb (Table S4), an 11.9-kb contig and 58 contigs shorter than 4 kb (26 kb in total). The 533-kb contig is largely *Crocosphaera*-like (69% of its length at ≥97% identity to *Crocosphaera* genomes) and has a read depth similar to that of the chromosome, but it carries no rRNA, tRNA or ribosomal-protein genes, its ends lie in repeated sequence, and it was not joined to the chromosome in either assembly or by long reads, so its placement could not be resolved. The two circular contigs, spanned at their junctions by 985 and 954 Nanopore reads, respectively, with ≥1 kb aligned on both sides, were classified as plasmid-like by geNomad v1.13.0 (11) (marker-based classification; plasmid scores 0.72 and 0.74) and annotated with the NCBI Conserved Domain Database (12) and eggNOG-mapper v2.1.13 (13). They encode transposases, site-specific recombinases and toxin–antitoxin modules; the 18.3-kb contig also encodes a putative CyRepA-family replication protein, and the 41.4-kb contig phycoerythrin-related genes distinct from those on the chromosome. Because the host of the circular contigs in this non-axenic culture could not be established and the 533-kb contig could not be placed, these sequences were excluded from all analyses, as were plasmids of the reference genomes. Targeted searches found no copies of *narB* or *nrtP*, no annotated nitrite reductase and none of the missing dTDP-L-rhamnose steps on them.

The genome was annotated with Prokka v 1.15.6 (--compliant; ref. 14), and pseudogenes were identified using pseudofinder (15) with the nr database. All analyses in this study used the study-specific Prokka annotation, are deposited in Zenodo (see Data, Materials, and Software Availability in the main text). The ceCf genome has been deposited at DDBJ/ENA/GenBank under accession JCHONA000000000 (version JCHONA010000000; BioProject PRJNA1552751; BioSample SAMN64545649).

**Sequencing and assemblies from frozen filament**

*Climacodium* filaments collected during the cruise were preserved on 30 µm filters at −80°C. Individual filaments were excised and subjected to single-cell DNA extraction using the PicoPLEX Single Cell WGA kit (R300672), yielding ~2.5 µg DNA. Remaining filter material containing dispersed *Climacodium* cells was disrupted with metal beads and extracted with the DNeasy Plant Pro Kit (69204) according to the manufacturer's instructions.

For both the single filament *Climacodium* sample (CE) and the remaining filter sample (LF), 350 ng DNA per sample was used to prepare Illumina libraries with the NEBNext Ultra II FS DNA Library Prep Kit (E7805) with a 20 min fragmentation step targeting 150–250 bp inserts, followed by indexing with NEBNext Multiplex Oligos for Illumina Dual Index Primers Set 1 (E7600S). Libraries were quantified by Qubit and profiled by Bioanalyzer.

Reads were trimmed with fastp (--qualified_quality_phred 20 --unqualified_percent_limit 20; ref. 2) and assembled with SPAdes v4.2.0 (--meta mode; ref. 16). Barrnap (17) (https://github.com/tseemann/barrnap) was used to identify 16S rRNA genes in assembled contigs.

Before deposition, the near-complete 16S rRNA gene sequence recovered from the CE assembly (1,482 bp) was screened for chimeras with VSEARCH v2.32.0 (18) (uchime_ref against the SILVA gold reference); it was identical over its full length to both 16S rRNA gene copies in the ceCf genome.

For a taxon-focused diatom assembly, CE and LF reads were classified with Kraken 2 v2.1.3 (19) (k2_standard_20260226). Reads assigned to Bacillariophyta in the two libraries were pooled, normalized with bbnorm (20) using defaults parameters and co-assembled with SPAdes v4.2.0 (16). The resulting contigs (diatom-only CE + LF assembly) were annotated with Prokka (14).

Assembly statistics were evaluated with QUAST (21), yielding for the CE assembly 28,661 contigs totalling 20.8 Mb (largest contig 12.8 kb, GC 38.8%, N50 632 bp) and for the diatom-only (CE + LF) assembly 71 contigs totaling 50.4 kb (largest contig 1.9 kb, GC 37.3%, N50 712 bp), with no ambiguous bases detected in either assembly.

Two RbcL proteins were annotated in the diatom-only (CE + LF) assembly. One matched *Lithodesmiales* sequences, including the previously published partial RbcL of *C. frauenfeldianum* (QCR98516.1; ref. 22), and was used as a BLASTP query against NCBI nr to retrieve diatom, red algal and other red-plastid RbcL sequences; the other matched diatoms outside Lithodesmiales (best-hit *Bacillariales*) and was not analysed further. Sequences were aligned with MUSCLE v5 (23) and trimmed using ClipKIT (24) with default settings; a maximum likelihood phylogeny was inferred with IQ-TREE v3 (25) (model selected with ModelFinder (26)) and rooted on the red-algal and red-plastid outgroup clade, recovering the *Climacodium* RbcL within Lithodesmiales (Fig. S2). Similarly, the CE-derived 16S rRNA gene (GenBank QB274565) and reference sequences (including AF193247.1 from Carpenter and Janson (27)) were aligned with MUSCLE v5 and analysed with IQ-TREE v3 to confirm endosymbiont identity.

#### Isotope labelling and nanoSIMS measurements

*Climacodium*-enriched seawater was prepared by hand-picking filaments from surface net tows into 200 µm-filtered seawater. Experimental bottles (4.4 L) were filled with filtered seawater plus 2 mL of *Climacodium*-enriched water and amended with 100 mL of $^{15}N$-enriched seawater and 1 mL of 47 mM $^{13}C$-bicarbonate ($NaH^{13}CO_3$). Control bottles lacked $^{15}N$ enrichment and received regular bicarbonate. Bottles were sealed without headspace and incubated on deck for 12 h of night, 12 h of day, or 24 h (night then day), with nighttime bottles shaded and daytime bottles exposed to natural, blue-filtered light; temperature was maintained by circulating seawater.

At the end of incubations, samples were filtered onto 30 µm polycarbonate filters. Filters were fixed in 4% paraformaldehyde in phosphate-buffered saline for 12 h at 4 °C, washed, and mounted on pre-sputtered (Au/Pd-coated) filters. After three PBS washes, filters were frozen at −80 °C until nanoSIMS analysis.

#### NanoSIMS measurements

Samples were loaded into a Cameca NanoSIMS 50L ion microprobe and were pumped down to ultra-high vacuum ($10^{-9}$ Torr) for analysis. Ion imaging was conducted using a 16 keV $Cs^+$ primary ion beam (~5 pA) focused into ca. 100 nm spot diameter (256 × 256 pixels, dwell time 1 ms per pixel). Seven electron multiplier detectors were set to simultaneously collect the masses of $^{12}C^-$, $^{13}C^-$, $^{12}C_2^-$, $^{12}C^{13}C^-$, $^{12}C^{14}N^-$, $^{12}C^{15}N^-$, and $^{32}S^-$ using a mass resolution $M/\Delta M > 9000$. In addition, a secondary electron image was captured at each scan. Under the $Cs^+$ primary ion beam the diatom frustule results in the cell surface becoming charged and implantation of the beam, and the production of secondary ions, is impeded. Thus, an area (~50 $µm^2$) containing the target symbiont cells was identified using the secondary electron image and was pre-sputtered for 10–15 min under a high current (D1-0 or D1-1) to expose the symbionts within the frustule. The presputtering protocol in most cases destroyed the diatom frustule. The exposed target symbiont cells were then analyzed with 30–50 planes being rastered. Atom percent abundance was calculated as follows:

(1) $\text{Atom\% } ^{15}N = {}^{15}N^{12}C / (^{14}N^{12}C + {}^{15}N^{12}C) \times 100$

(2) $\text{Atom\% } ^{13}C = [^{12}C^{13}C / (^{12}C_2 + {}^{12}C^{13}C)] \times ½ \times 100$

Finally, the nitrogen and carbon fixation rates per symbiont cell were determined using the following equation:

(3) $\rho \text{ (fmol cell}^{-1} \text{ d}^{-1}) = [(\text{Atom\%}_{sample} - \text{Atom\%}_{normal}) / (\text{Atom\%}_{substrate} - \text{Atom\%}_{normal})] \times B / T$

Where $\rho$ equals the absolute uptake rate per cell; $\text{Atom\%}_{sample}$, $\text{Atom\%}_{normal}$, and $\text{Atom\%}_{substrate}$ equal the atom% $^{15}N$ or $^{13}C$ of the enriched ($T_{final}$) or unenriched ($T_0$) sample and of the respective added $^{15}N$- or $^{13}C$-enriched substrate. Substrate enrichments were measured for $N_2$ following Kana et al. (28) and calculated for $HCO_3^-$ based on ambient concentrations. In addition, T is incubation time in days and B is the per-cell biomass estimate determined from biovolumes as in Krupke et al. (29) and converted to units of N using C:N estimates from Martínez-Pérez et al. (30).

Since only the symbiont cells are measured here it is unknown if freshly fixed N is transferred to the host and rates are therefore likely underestimated. Likewise, we cannot determine if there is flow of C between the host and the symbiont. Depending on the direction of C flow, from host to symbiont or from symbiont to host, the reported C fixation rates would be over- or underestimated respectively.

#### Genomic analyses

Genome completeness was assessed with BUSCO v5.8.2 (cyanobacteriota_odb12 dataset; ref. 31), yielding 97.9% complete BUSCOs (97.6% single-copy, 0.3% duplicated) and low fractions of fragmented and missing markers.

Orthologous groups across 33 proteomes of *Crocosphaera* and related unicellular cyanobacteria, UCYN-A1 and diatom diazoplasts, all annotated with Prokka, were identified with OrthoFinder v2.5.5 using default settings (32). Orthogroups with elevated copy number in ce*Cf* were those with at least two ce*Cf* genes and more ce*Cf* genes than in any other proteome; each ce*Cf* gene was counted under its own COG category, assigned with COGclassifier (37). Taxonomic placement was determined using GTDB-Tk (v2.6.1, classify workflow; ref. 33) against GTDB release R226 (34).

Pangenome analysis of *C. watsonii* strains was performed with the anvi’o pangenome suite (35) to generate a core-genome alignment, which was used as input for phylogenetic inference in IQ-TREE v3 (25) using modelfinder.

Candidate pseudogenes were identified in the ceCf genome and six *Crocosphaera watsonii* genomes using Pseudofinder (15) in all genomes listed in main text Table 1, using DIAMOND searches against the NCBI nr database with default settings; the functional analysis described below was restricted to ceCf and six *Crocosphaera watsonii* genomes. Because the predicted pseudogene sequences frequently contained disrupted open reading frames, putative coding regions were inferred using eggNOG-mapper (13) with DIAMOND-based translated similarity searches (--itype metagenome --genepred search), and functional annotations were transferred from orthologous groups in the eggNOG database. The resulting nucleotide coding fragments were translated separately using Biopython (36), applying bacterial genetic code 11 and terminating translation at the first in-frame stop codon. The inferred peptide fragments and orthologs identified via Orthofinder were subsequently assigned to COGs and their associated functional categories using COGclassifier (37) and the COG database (38). Fragment-level assignments originating from the same pseudogene locus were consolidated to avoid counting multiple fragments of a single disrupted gene as independent pseudogenes.

Functional annotation and metabolic reconstruction were carried out in anvi’o v8 (35) using the function estimate-metabolism (39) mapping genes to KEGG modules (40). Insertion sequence elements were detected using ISEScan v1.7.3 (41), followed by manual curation and validation against the ISfinder database (42).

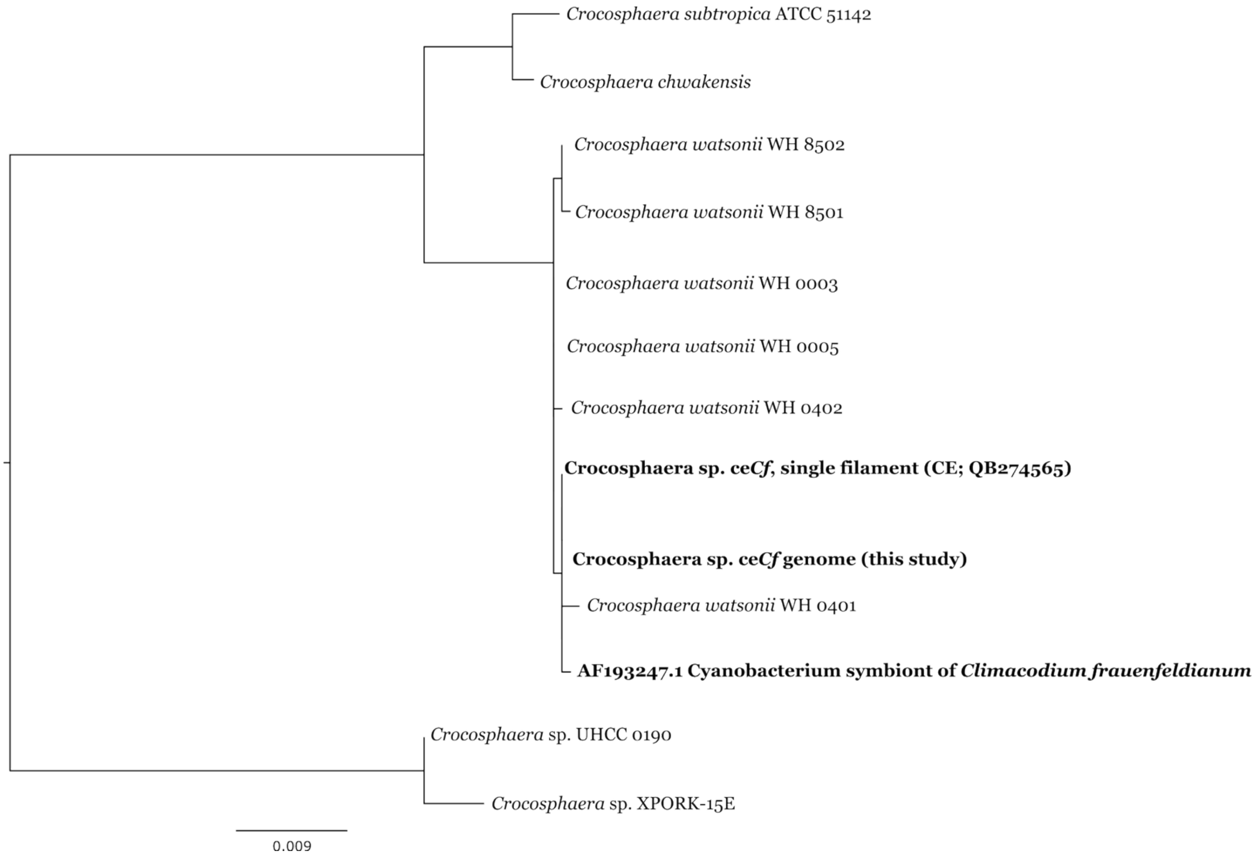


**Fig. S1. 16S phylogeny.** Maximum likelihood phylogeny of 16S rRNA gene sequences confirming the identity of the *Climacodium frauenfeldianum* cyanobacterial endosymbiont. The 16S rRNA gene sequence recovered from metagenomic assembly of a single *Climacodium* filament (CE assembly, GenBank QB274565) is shown alongside reference sequences from the *Crocosphaera/Cyanothece* lineage. The published sequence (AF193247.1) from Carpenter & Janson (27) is included for comparison. Scale bar indicates substitutions per site.

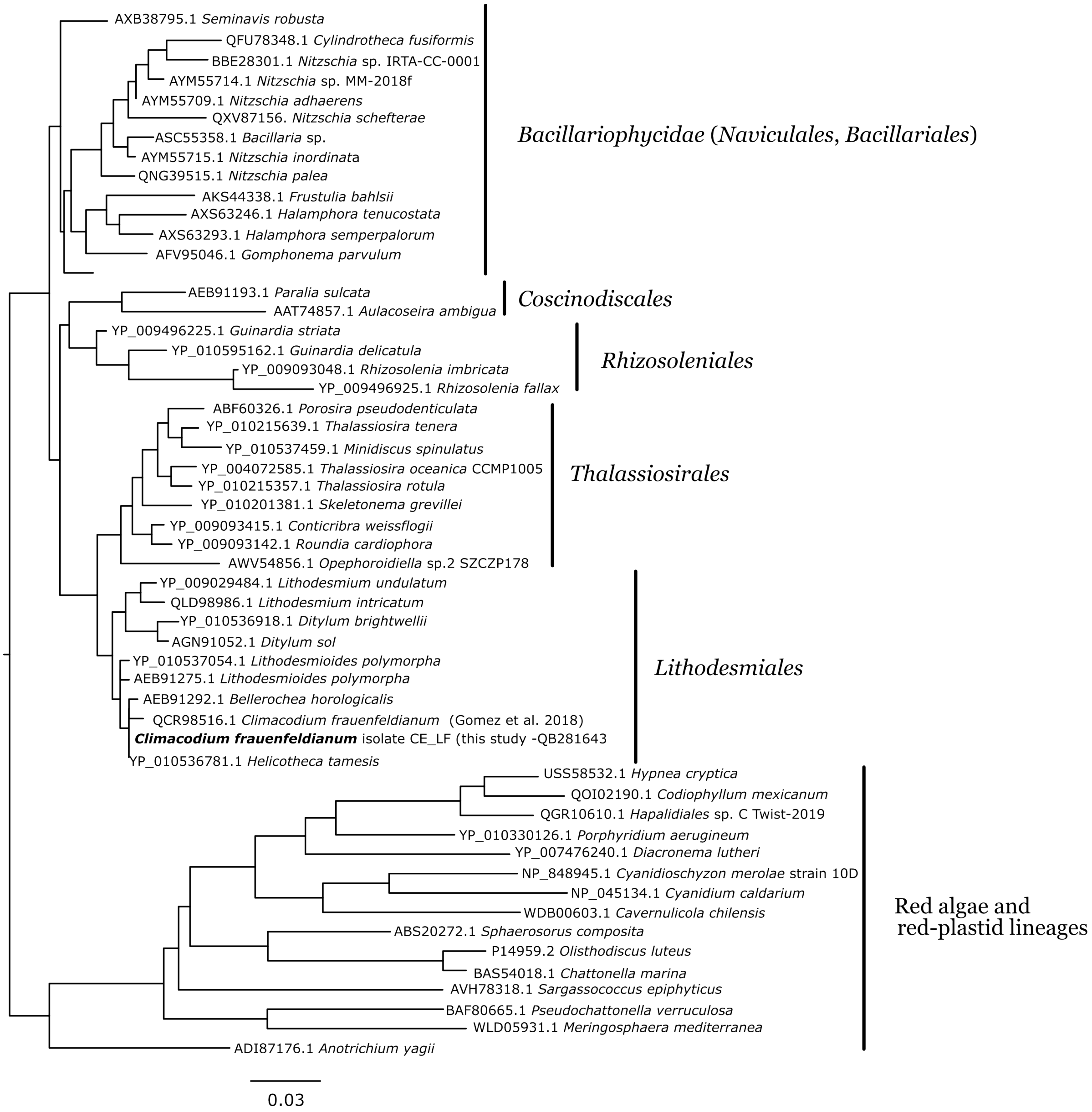


**Fig. S2. Rubisco large subunit (RbcL) protein phylogeny.** Maximum likelihood phylogeny of RbcL (ribulose-1,5-bisphosphate carboxylase/oxygenase large subunit) protein sequences placing *Climacodium frauenfeldianum* within the diatom order Lithodesmiales, consistent with the existing taxonomic placement of *C. frauenfeldianum* (22). The *C. frauenfeldianum* RbcL from this study (in bold; GenBank QB281643) was recovered from a diatom-only assembly of Bacillariophyta-classified reads pooled from the single-filament (CE) and filter (LF) libraries; QCR98516.1 is the previously published partial sequence (22). Outgroup sequences comprise red algae (*Rhodophyta*) and other lineages with red-algal-derived plastids (haptophytes, stramenopile algae and the centrohelid *Meringosphaera*), and the tree is rooted on this outgroup clade. Scale bar indicates substitutions per site.

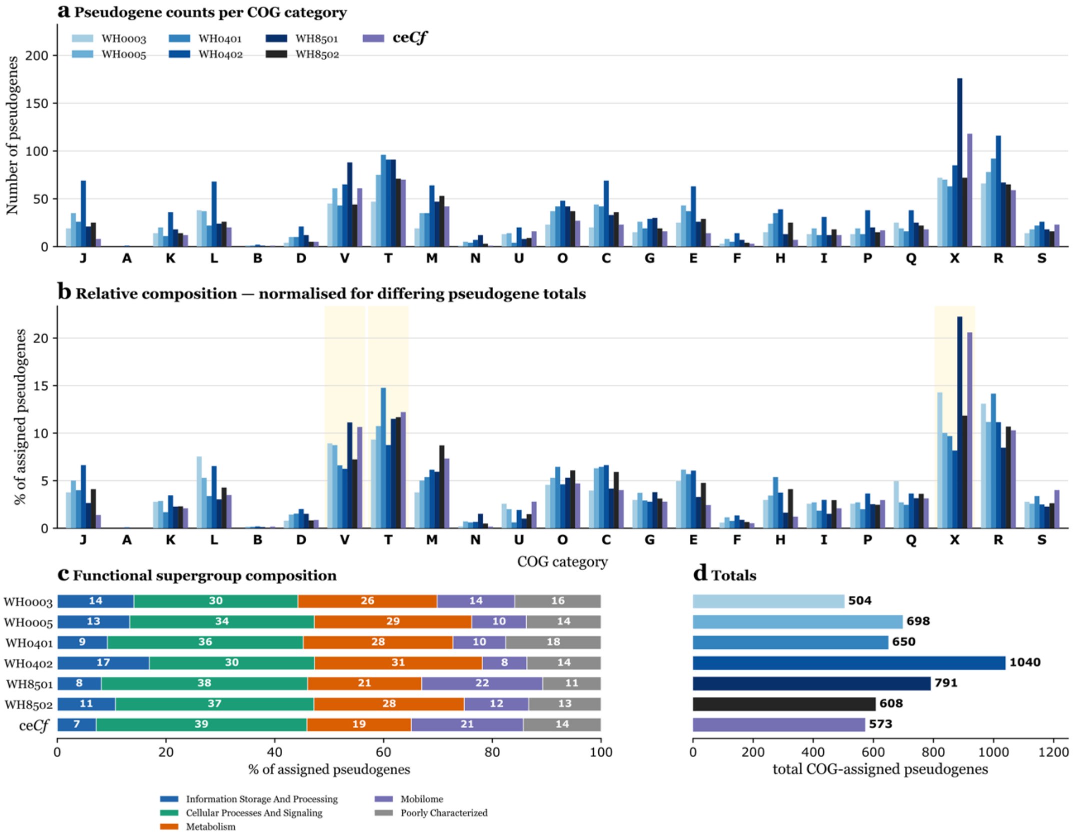


**Fig. S3. Pseudogene functional composition distinguishes the ceCf and Crocosphaera watsonii WH8501 from other C. watsonii strains.** **(a)** Pseudogene counts per COG category. **(b)** The same data as the percentage of COG-assigned pseudogenes per genome, correcting for the approximately two-fold range in pseudogene totals (504–1040; panel D); categories X, V and T are shaded. **(c)** Composition by functional supergroup; values below 5.5 % are unlabelled. **(d)** Total COG-assigned pseudogenes per genome. Pseudogenes without a COG assignment were excluded throughout. ceCf and *C. watsonii* WH8501 share a pseudogene profile distinct from the remaining strains. Mobilome-associated pseudogenes (X) account for 20.6 % (n = 118) and 22.3 % (n = 176) of assignments in the two genomes, against 8.2–14.3 % elsewhere, and both show the lowest proportions in information storage and processing (7.2 % and 8.1 %) and metabolism (19.2 % and 21.0 %) with the highest in cellular processes and signalling (38.7 % and 37.9 %). The WH8501 signal is consistent with its documented transposase expansion and elevated gene duplication relative to other *C. watsonii* strains (43), including direct evidence of transposase-mediated gene inactivation. The convergence of ceCf on this profile indicates that mobile-element turnover, rather than genome size alone, shapes pseudogene composition in both lineages, and points to comparably dynamic genome architectures despite their contrasting ecological contexts.

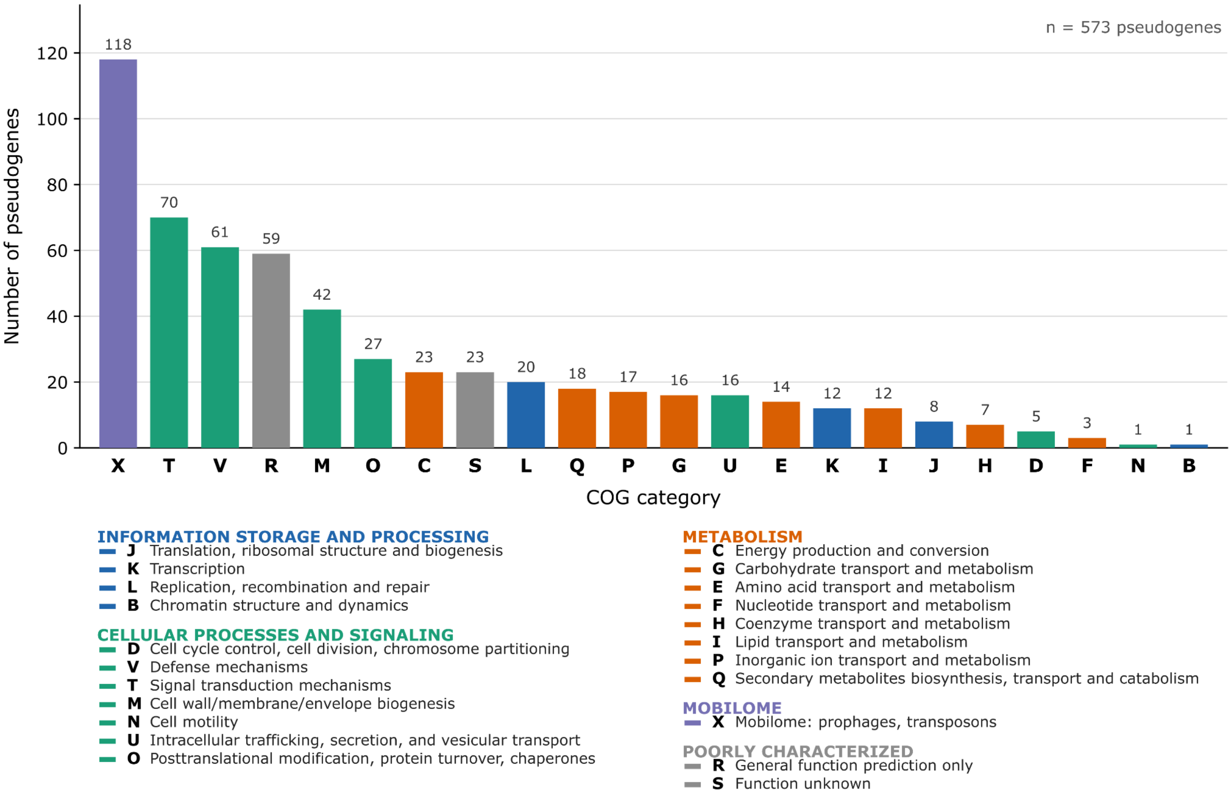



**Fig. S4. Pseudogenes functional categories.** Distribution across Clusters of Orthologous Groups (COG) categories of the 573 COG-assigned pseudogenes identified in the *C. frauenfeldianum* endosymbiont genome. Categories are ordered by decreasing count and coloured by functional supergroup: information storage and processing (blue), cellular processes and signalling (green), metabolism (orange), mobilome (purple) and poorly characterised (grey). Pseudogenes lacking a COG assignment were excluded. Mobilome-associated genes (X: prophages, transposons) constitute the single largest category (n = 118; 20.6 % of assigned pseudogenes)

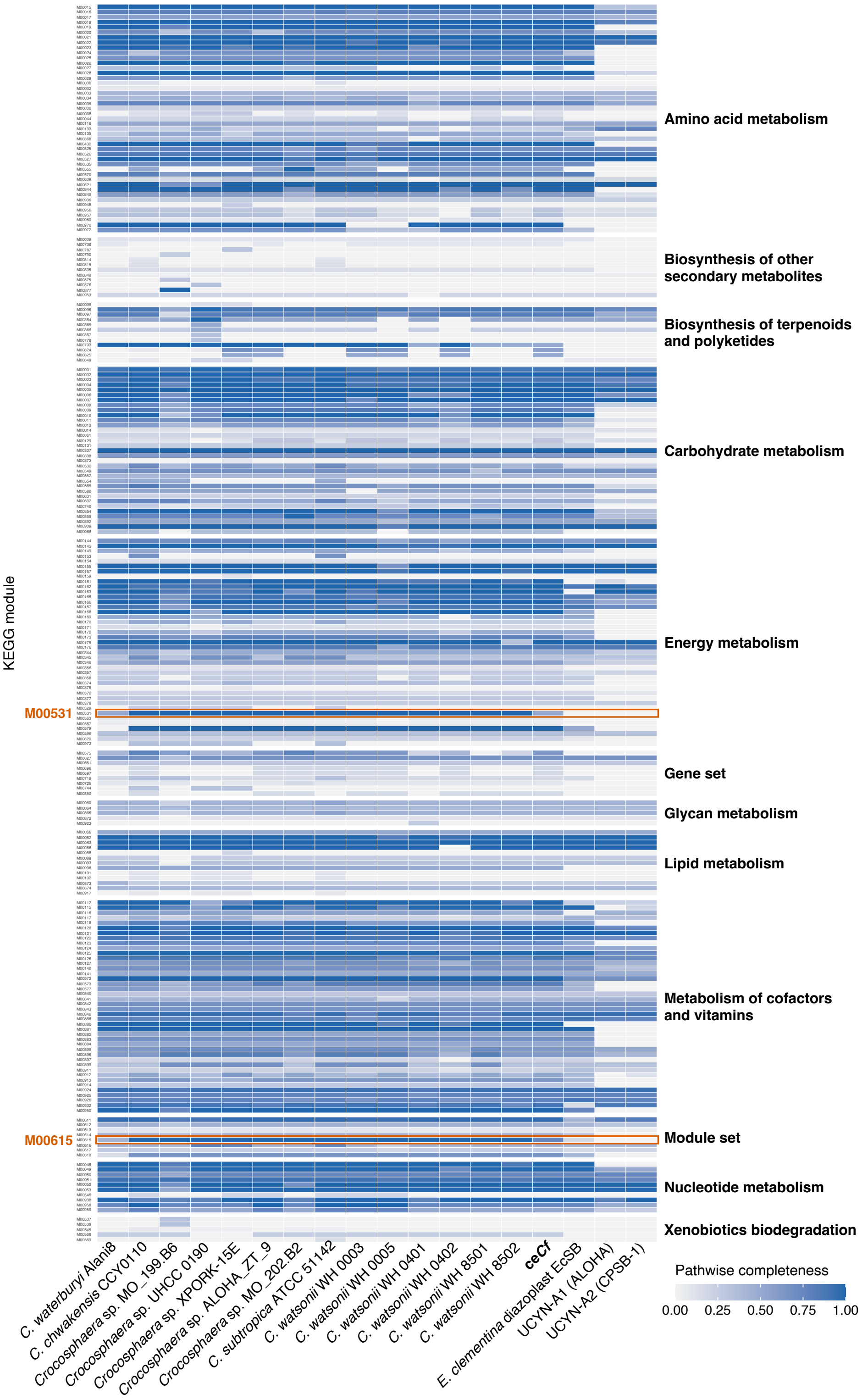

KEGG module
Amino acid metabolism
M00015
M00016
M00017
M00018
M00019
M00020
M00021
M00022
M00023
M00024
M00025
M00026
M00027
M00028
M00029
M00030
M00032
M00033
M00034
M00035
M00036
M00038
M00044
M00118
M00133
M00135
M00368
M00432
M00525
M00526
M00527
M00535
M00555
M00570
M00609
M00621
M00844
M00845
M00936
M00948
M00956
M00957
M00960
M00970
M00972
Biosynthesis of other secondary metabolites
M00039
M00736
M00787
M00790
M00814
M00815
M00835
M00848
M00875
M00876
M00877
M00953
Biosynthesis of terpenoids and polyketides
M00095
M00096
M00097
M00364
M00365
M00366
M00367
M00778
M00793
M00824
M00825
M00849
Carbohydrate metabolism
M00001
M00002
M00003
M00004
M00005
M00006
M00007
M00008
M00009
M00010
M00011
M00012
M00014
M00061
M00129
M00131
M00307
M00308
M00373
M00532
M00549
M00552
M00554
M00565
M00580
M00631
M00632
M00740
M00854
M00855
M00892
M00909
M00968
Energy metabolism
M00144
M00145
M00149
M00153
M00154
M00155
M00157
M00159
M00161
M00162
M00163
M00165
M00166
M00167
M00168
M00169
M00170
M00171
M00172
M00173
M00175
M00176
M00344
M00345
M00346
M00356
M00357
M00358
M00374
M00375
M00376
M00377
M00378
M00529
M00531
M00531
M00563
M00567
M00579
M00596
M00620
M00973
Gene set
M00575
M00627
M00651
M00696
M00697
M00718
M00725
M00744
M00850
Glycan metabolism
M00060
M00064
M00866
M00872
M00923
Lipid metabolism
M00066
M00082
M00083
M00086
M00088
M00089
M00093
M00098
M00101
M00102
M00873
M00874
M00917
Metabolism of cofactors and vitamins
M00112
M00115
M00116
M00117
M00119
M00120
M00121
M00122
M00123
M00124
M00125
M00126
M00127
M00140
M00141
M00572
M00573
M00577
M00840
M00841
M00842
M00843
M00846
M00868
M00880
M00881
M00882
M00883
M00884
M00895
M00896
M00897
M00899
M00911
M00912
M00913
M00914
M00924
M00925
M00926
M00932
M00950
Module set
M00611
M00612
M00613
M00614
M00615
M00615
M00616
M00617
M00618
Nucleotide metabolism
M00048
M00049
M00050
M00051
M00052
M00053
M00546
M00938
M00958
M00959
Xenobiotics biodegradation
M00537
M00538
M00545
M00568
M00569
C. waterburyi Alani8
C. chwakensis CCY0110
Crocosphaera sp. MO_199.B6
Crocosphaera sp. UHCC 0190
Crocosphaera sp. XPORK-15E
Crocosphaera sp. ALOHA_ZT_9
Crocosphaera sp. MO_202.B2
C. subtropica ATCC 51142
C. watsonii WH 0003
C. watsonii WH 0005
C. watsonii WH 0401
C. watsonii WH 0402
C. watsonii WH 8501
C. watsonii WH 8502
ceCf
E. clementina diazoplast EcSB
UCYN-A1 (ALOHA)
UCYN-A2 (CPSB-1)
Pathwise completeness
0.00 0.25 0.50 0.75 1.00

**Fig. S5. KEGG metabolic modules reconstruction.** Heatmap of KEGG module completeness scores across *Crocosphaera/Cyanothece* lineage members and obligate endosymbionts. Completeness scores (0–1) for each KEGG module (M-numbers) were estimated using the anvi-estimate-metabolism workflow in Anvi'o v8 (35, 39) for ceCf, free-living *C. watsonii* strains, *UCYN-A*, and diazoplast. Modules are grouped by KEGG pathway category (rows); the facultative endosymbiont ceCf retains a metabolic profile broadly similar to free-living *C. watsonii*, in contrast to the extensive module losses observed in *UCYN-A* and diazoplasts.

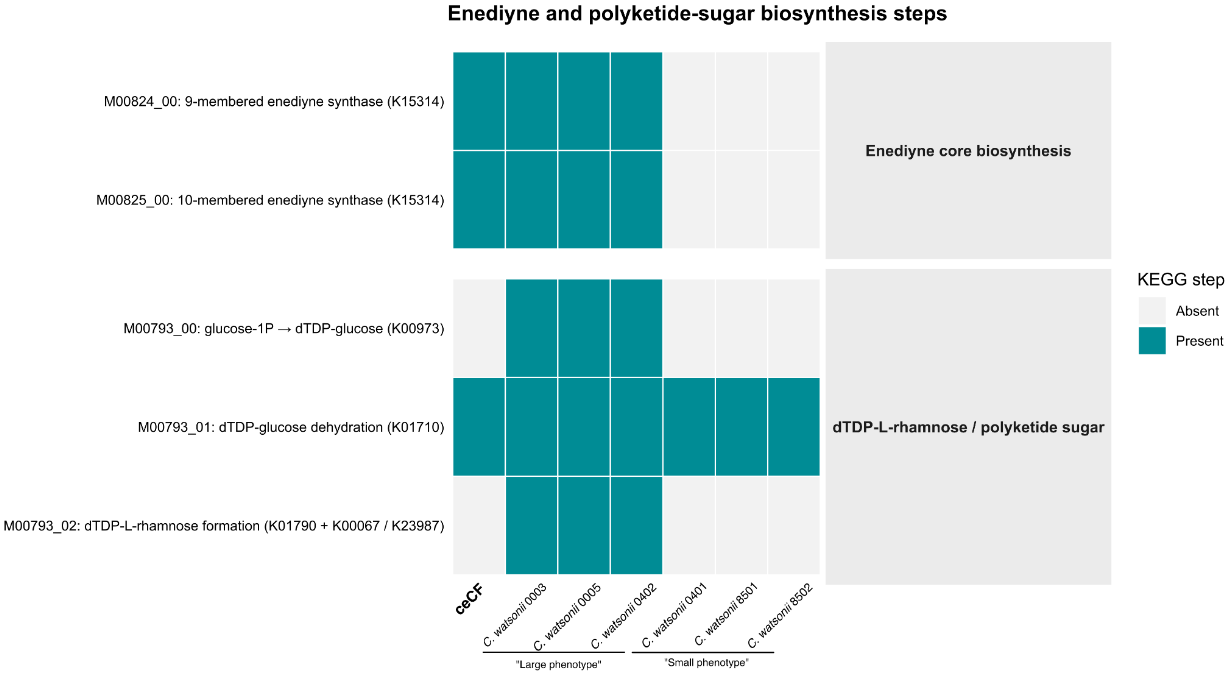


**Fig. S6. Stepwise presence of enediyne and dTDP-L-rhamnose biosynthesis genes.** KEGG module steps scored as present (teal) or absent (grey) from anvi'o stepwise completeness estimates, for ceCf and six *Crocosphaera watsonii* strains. Upper block: enediyne polyketide synthase (K15314), shared by the 9- and 10-membered enediyne core modules (M00824, M00825). Lower block: the three steps of dTDP-L-rhamnose biosynthesis (M00793). Large-cell strains (WH0003, WH0005, WH0402) encode the enediyne synthase and the complete dTDP-L-rhamnose pathway, both of which are reduced or absent in small-cell strains (WH0401, WH8501, WH8502), which retain only dTDP-glucose 4,6-dehydratase (K01710). ceCf is intermediate: it shares the enediyne synthase with the large-cell strains while displaying the partial dTDP-L-rhamnose configuration of the small-cell strains.

**Table S1.** Cyanobacterial genomes included in the phylogenomic analyses. Short labels are used in the text and figures; database organism names and assembly accessions are provided for reproducibility. GTDB reference genomes shown in Fig. 3a are not listed.

| short label | Genome represented | Accession | Group |
| --- | --- | --- | --- |
| ceCf | *Crocosphaera sp. ceCf* | JCHONA000000000 | Climacodium endosymbiont (this study) |
| *Crocosphaera* Alani8 | *Crocosphaera* sp. Alani8 | GCF_038442745.1 | Free-living *Crocosphaera* |
| *C. chwakensis* | *Crocosphaera chwakensis* CCY0110 | GCF_000169335.1 | Free-living *Crocosphaera* |
| *Crocosphaera* MO_199.B6 | *Crocosphaera* sp., isolate MO_199.B6 | GCA_030064935.1 | Free-living *Crocosphaera* |
| *Crocosphaera* UHCC 0190 | *Crocosphaera* sp. UHCC 0190 | GCF_034932065.1 | Free-living *Crocosphaera* |
| *Crocosphaera* XPORK-15E | *Crocosphaera* sp. XPORK-15E | GCF_034931425.1 | Free-living *Crocosphaera* |
| *Crocosphaera* ALOHA_ZT | *Crocosphaera* sp., isolate ALOHA_ZT_9 | GCF_022448125.1 | Free-living *Crocosphaera* |
| *Crocosphaera* MO_202.B2 | *Crocosphaera* sp., isolate MO_202.B2 | GCF_030064895.1 | Free-living *Crocosphaera* |
| C. *subtropica* | *Crocosphaera subtropica* ATCC 51142 | GCF_000017845.1 | Free-living *Crocosphaera* |
| *C. watsonii* WH 8501 | *Crocosphaera watsonii* WH 8501 | GCF_000167195.1 | Free-living *Crocosphaera* |
| *C. watsonii* WH 8502 | *Crocosphaera watsonii* WH 8502 | GCF_001039555.1 | Free-living *Crocosphaera* |
| *C. watsonii* WH 0401 | *Crocosphaera watsonii* WH 0401 | GCF_001039615.1 | Free-living *Crocosphaera* |
| *C. watsonii* WH 0402 | *Crocosphaera watsonii* WH 0402 | GCF_001039635.1 | Free-living *Crocosphaera* |
| *C. watsonii* WH 0003 | *Crocosphaera watsonii* WH 0003 | GCF_000235665.1 | Free-living *Crocosphaera* |
| *C. watsonii* WH 0005 | *Crocosphaera watsonii* WH 0005 | GCF_001050835.1 | Free-living *Crocosphaera* |
| *E. clementina* diazoplast | Cyanobacterial endosymbiont of *Epithemia clementina* EcSB | GCF_029919255.1 | Diatom diazoplast |
| *UCYN-A1* (ALOHA) | “Candidatus *Atelocyanobacterium thalassa*” isolate ALOHA | GCF_000025125.1 | Haptophyte-associated UCYN-A1 (44) |

| short label | Genome represented | Accession | Group |
| --- | --- | --- | --- |
| *UCYN-A2* (CPSB-1) | Cyanobacterial endosymbiont of *Braarudosphaera bigelowii*, isolate CPSB-1 | GCF_020885515.1 | *B. bigelowii*-associated UCYN-A2 (45) |

**Table S2.** Additional genomes used for the pangenome and core-genome analyses.

| short label | Genome represented | Accession |
| --- | --- | --- |
| *Crocosphaera* 123 (SU2) | Unicellular cyanobacterium SU2; assembly name croco123, record suppressed | GCF_002110465.1 |
| *E. adnata* diazoplast EadnSB | Cyanobacterial endosymbiont of *Epithemia adnata*, isolate EadnSB Bon19 | GCA_046116335.1 |
| *E. pelagica* diazoplast uoEpiScrs1 | Cyanobacterium sp. uoEpiScrs1, endosymbiont of *Epithemia pelagica* UHM3201 | GCA_947331815.1 |
| *E. turgida* diazoplast EtSB | Cyanobacterial endosymbiont of *Epithemia turgida*, isolate EtSB Lake Yunoko | GCF_000829235.1 |
| *R. gibba* diazoplast | Cyanobacterial endosymbiont of *Rhopalodia gibba* | GCA_045159875.1 |
| *Ca. Tectiglobus diatomicola* | “Candidatus *Tectiglobus diatomicola*” | GCA_039583345.1 |
| *R. gibberula* diazoplast RgSB | Cyanobacterium endosymbiont of *Rhopalodia gibberula* isolate RgSB | GCF_003574135.1 |

#### Table S3

**ce*Cf* falls within the *Crocosphaera watsonii* species boundary, sharing 98.8–99.0% average nucleotide identity with all six reference genomes.** Pairwise ANI was estimated with FastANI (46) v1.34 using the ceCf assembly as query against six free-living *C. watsonii* genomes (WH 0003, WH 0005, WH 0401, WH 0402, WH 8501, WH 8502). Columns report the query genome, reference genome, ANI (%), the number of bidirectional fragment mappings, and the total number of query fragments. All comparisons exceed the 95% ANI threshold conventionally used for prokaryotic species delineation, with the highest identity to WH 0401 (99.03%). The fraction of mapped fragments varies from 52.3% (WH 0401) to 74.9% (WH 8501) and reflects differences in reference assembly contiguity and repeat content rather than sequence divergence, so ANI values are computed over the shared, mappable portion of each genome pair. ce*Cf* genome was used as query, AF: aligned fraction.

| Reference | ANI % | Mapped frags | Total frags | AF |
| --- | --- | --- | --- | --- |
| WH_0401 | 99.0276 | 1021 | 1951 | 52% |
| WH_8502 | 98.9706 | 1081 | 1951 | 55% |
| WH_0003 | 98.8491 | 1262 | 1951 | 65% |
| WH_0402 | 98.8351 | 1185 | 1951 | 61% |
| WH_0005 | 98.7565 | 1198 | 1951 | 61% |
| WH_8501 | 98.7549 | 1461 | 1951 | 75% |

**Table S4.** Plasmid-like circular contigs in the ce*Cf* Unicycler assembly. **(a) Contig features. (b)** Predicted genes in order along each contig, with consensus annotations. Both contigs were excluded from all analyses (Supplementary Methods).

**a**

| Contig | Length (bp) | Genes | Junction-spanning reads | Read depth (× chromosome) | geNomad score: plasmid / chromosome / virus | Plasmid marker enrichment | Plasmid hallmark genes |
|---|---|---|---|---|---|---|---|
| 41.4-kb contig | 41,358 | 43 | 985 | 8.62 | 0.72 / 0.28 / <0.01 | 0.67 | 0 |
| 18.3-kb contig | 18,271 | 19 | 954 | 8.56 | 0.74 / 0.26 / 0.01 | 1.96 | 0 |

**b**

| Gene | Position (strand) | Length (aa) | Annotation | Category | Closest eggNOG ortholog (% aa identity) | geNomad marker |
|---|---|---|---|---|---|---|
| **41.4-kb contig (Unicycler contig 3; 43 genes)** | | | | | | |
| 1 | 48–1,070 (+) | 340 | Tn3-family transposase, N-terminal fragment (DUF4158)[b] | Mobile element | *Calothrix* sp. PCC 7103 (51%) | PP |
| 2 | 1,070–1,936 (+) | 288 | Tn3-family transposase, C-terminal DDE-domain fragment[b] | Mobile element | *Nostoc punctiforme* PCC 73102 (80%) | – |
| 3 | 1,970–2,434 (−) | 154 | IS982-family transposase, partial | Mobile element | *Crocosphaera subtropica* ATCC 51142 (81%) | – |
| 4 | 2,431–2,811 (−) | 126 | Hypothetical protein | Unknown | *Crocosphaera chwakensis* CCY0110 (69%) | PP |
| 5 | 3,022–3,648 (+) | 208 | IS607-family serine recombinase/transposase (ISSoc2-like) | Mobile element | *Halothece* sp. PCC 7418 (78%) | – |
| 6 | 3,990–4,649 (−) | 219 | Phycobiliprotein lyase, CpeZ-like (HEAT repeats) | Phycobilisome | *Trichodesmium erythraeum* IMS101 (65%) | – |
| 7 | 4,800–5,285 (−) | 161 | Ankyrin-repeat protein | Other | *Trichodesmium erythraeum* IMS101 (41%) | – |
| 8 | 5,282–5,581 (−) | 99 | Ankyrin-repeat protein | Other | *Trichodesmium erythraeum* IMS101 (71%) | – |
| 9 | 5,709–6,197 (−) | 162 | Phycoerythrin α subunit (CpeA/MpeA-like) | Phycobilisome | *Trichodesmium erythraeum* IMS101 (71%) | CP |
| 10 | 6,290–6,823 (−) | 177 | Phycoerythrin β subunit (CpeB-like) | Phycobilisome | *Trichodesmium erythraeum* IMS101 (75%) | CP |
| 11 | 6,957–7,823 (+) | 288 | Phycobiliprotein lyase, MpeU-like (HEAT repeats) | Phycobilisome | *Trichodesmium erythraeum* IMS101 (54%) | – |
| 12 | 7,755–7,955 (−) | 66 | Hypothetical protein | Unknown | – | – |
| 13 | 7,986–9,269 (−) | 427 | TnpB-family transposase (IS891/IS1136/IS1341 group) | Mobile element | *Rippkaea orientalis* PCC 8801 (89%) | – |
| 14 | 9,473–12,427 (−) | 984 | Phycobilisome linker polypeptide, ApcE-like | Phycobilisome | *Leptolyngbya* sp. Heron Island J (60%) | CP |
| 15 | 13,427–14,383 (−) | 318 | Tyrosine recombinase (XerC/XerD-like) | Mobile element | *Myxosarcina* sp. GI1 (51%) | – |
| 16 | 14,481–14,738 (−) | 85 | Conserved protein (DUF4164/XhlA domain) | Unknown | *Crocosphaera chwakensis* CCY0110 (56%) | – |
| 17 | 14,988–15,683 (+) | 231 | Hypothetical protein (weak similarity to FimV) | Unknown | *Synechococcus* sp. NKBG15041c (46%) | – |

| Gene | Position (strand) | Length (aa) | Annotation | Category | Closest eggNOG ortholog (% aa identity) | geNomad marker |
| --- | --- | --- | --- | --- | --- | --- |
| 18 | 15,658–15,801 (+) | 47 | Hypothetical protein | Unknown | – | – |
| 19 | 16,433–19,867 (−) | 1144 | DNA primase (CHC2 zinc finger, PriCT-2 domain) | Replication | *Myxosarcina* sp. GI1 (32%) | VP |
| 20 | 21,303–22,097 (+) | 264 | Phycobilisome rod linker polypeptide (CpcC-like) | Phycobilisome | *Leptolyngbya* sp. PCC 7376 (65%) | CP |
| 21 | 22,193–22,474 (+) | 93 | Phycobilisome rod-capping linker (CpcD-like) | Phycobilisome | *Trichodesmium erythraeum* IMS101 (64%) | CP |
| 22 | 22,618–22,941 (+) | 107 | Nif11-domain protein[d] | Other | *Synechococcus* sp. KORDI-100 (58%) | CP |
| 23 | 22,942–24,363 (+) | 473 | Phycobiliprotein lyase-like HEAT-repeat protein | Phycobilisome | *Richelia intracellularis* HH01 (67%) | CP |
| 24 | 24,681–25,940 (−) | 419 | Phycobiliprotein lyase, CpeY-like (HEAT repeats) | Phycobilisome | *Oscillatoria* sp. PCC 10802 (54%) | CP |
| 25 | 25,937–26,614 (−) | 225 | Phycobilin lyase, CpeT/CpcT family | Phycobilisome | *Trichodesmium erythraeum* IMS101 (67%) | – |
| 26 | 26,671–27,159 (−) | 162 | Phycoerythrin α subunit (CpeA/MpeA-like) | Phycobilisome | *Trichodesmium erythraeum* IMS101 (74%) | CP |
| 27 | 27,290–27,823 (−) | 177 | Phycoerythrin β subunit (CpeB-like) | Phycobilisome | *Trichodesmium erythraeum* IMS101 (82%) | CP |
| 28 | 28,412–28,657 (−) | 81 | IS982-family transposase fragment | Mobile element | *Crocosphaera chwakensis* CCY0110 (97%) | – |
| 29 | 28,988–29,566 (−) | 192 | Tyrosine recombinase, FimB/FimE-like DNA invertase | Mobile element | *Fischerella* sp. PCC 9605 (55%) | – |
| 30 | 29,891–30,184 (+) | 97 | Relaxase (mobilization nuclease), N-terminal fragment[c] | Mobilization | *Rippkaea orientalis* PCC 8801 (48%) | – |
| 31 | 30,269–30,697 (+) | 142 | PIN-domain toxin (VapC-like) | Toxin–antitoxin | *Nodularia spumigena* CCY9414 (73%) | PC |
| 32 | 30,707–31,051 (+) | 114 | HicB-family protein, putative antitoxin | Toxin–antitoxin | *Chroococcidiopsis thermalis* PCC 7203 (62%) | PC |
| 33 | 32,158–33,075 (−) | 305 | Hypothetical protein | Unknown | – | – |
| 34 | 33,124–33,471 (−) | 115 | MazF/PemK-family toxin | Toxin–antitoxin | *Rippkaea orientalis* PCC 8801 (85%) | – |
| 35 | 33,458–33,682 (−) | 74 | ParD-family antitoxin (CC2985 family) | Toxin–antitoxin | *Rippkaea orientalis* PCC 8801 (86%) | – |
| 36 | 34,081–34,500 (−) | 139 | PIN-domain toxin (VapC-like) | Toxin–antitoxin | *Geminocystis herdmanii* PCC 6308 (67%) | PC |
| 37 | 34,490–34,711 (−) | 73 | Putative antitoxin paired with gene 36 (no conserved domain) | Toxin–antitoxin | *Geminocystis herdmanii* PCC 6308 (67%) | PC |
| 38 | 34,922–35,722 (+) | 266 | Tyrosine recombinase (XerC/XerD-like) | Mobile element | *Crocosphaera chwakensis* CCY0110 (93%) | – |
| 39 | 35,759–36,169 (−) | 136 | IS200/IS605-family transposase TnpA | Mobile element | *Crinalium epipsammum* PCC 9333 (56%) | – |
| 40 | 36,279–37,493 (+) | 404 | TnpB, IS200/IS605-family RNA-guided endonuclease | Mobile element | *Crinalium epipsammum* PCC 9333 (66%) | – |
| 41 | 38,226–39,149 (−) | 307 | IS5-family transposase, partial[b] | Mobile element | *Crocosphaera chwakensis* CCY0110 (83%) | – |

| Gene | Position (strand) | Length (aa) | Annotation | Category | Closest eggNOG ortholog (% aa identity) | geNomad marker |
|---|---|---|---|---|---|---|
| 42 | 39,283–39,753 (−) | 156 | IS5-family transposase, partial[b] | Mobile element | *Crocosphaera chwakensis* CCY0110 (88%) | – |
| 43 | 39,948–41,114 (+) | 388 | GH3-family acyl-adenylase (PaaK-like) | Other | *Pleurocapsa* sp. PCC 7327 (63%) | – |
| **18.3-kb contig (Unicycler contig 4; 19 genes)** | | | | | | |
| 1 | 2–1,429 (+) | 475 | Phage/plasmid primase, TOPRIM domain (TraC-like; DUF3987/DUF3991)[a] | Replication | *Crocosphaera chwakensis* CCY0110 (81%) | – |
| 2 | 1,490–1,903 (−) | 137 | Doc-family toxin (Fic/DOC domain) | Toxin–antitoxin | *Pleurocapsa* sp. PCC 7327 (74%) | – |
| 3 | 1,900–2,124 (−) | 74 | Antitoxin, SpoVT/AbrB (MazE-like) domain; Doc partner | Toxin–antitoxin | *Pleurocapsa* sp. PCC 7327 (83%) | PC |
| 4 | 2,323–6,690 (−) | 1455 | Plasmid replication protein, CyRepA1 family (DUF3854) | Replication | *Gloeothece verrucosa* PCC 7822 (33%) | – |
| 5 | 7,082–7,357 (−) | 91 | Hypothetical protein | Unknown | – | – |
| 6 | 7,812–8,222 (−) | 136 | IS200/IS605-family transposase TnpA | Mobile element | *Crinalium epipsammum* PCC 9333 (56%) | – |
| 7 | 8,290–9,546 (+) | 418 | TnpB, IS200/IS605-family RNA-guided endonuclease | Mobile element | *Crinalium epipsammum* PCC 9333 (66%) | – |
| 8 | 9,539–10,885 (+) | 448 | Ammonium transporter, Amt family | Transport | *Nostoc* sp. PCC 7120 (48%) | – |
| 9 | 10,886–11,854 (−) | 322 | Tyrosine recombinase (XerC/XerD-like) | Mobile element | *Crocosphaera chwakensis* CCY0110 (94%) | – |
| 10 | 11,857–12,075 (−) | 72 | Plasmid stability protein, putative antitoxin | Toxin–antitoxin | *Gloeocapsa* sp. PCC 73106 (86%) | PC |
| 11 | 12,081–12,503 (−) | 140 | PIN-domain toxin (VapC-like) | Toxin–antitoxin | *Rippkaea orientalis* PCC 8801 (81%) | PC |
| 12 | 12,692–13,003 (−) | 103 | Conserved protein (DUF4164/XhlA domain) | Unknown | *Crocosphaera chwakensis* CCY0110 (66%) | – |
| 13 | 13,215–14,090 (+) | 291 | Hypothetical protein | Unknown | *Myxosarcina* sp. GI1 (49%) | – |
| 14 | 14,171–14,398 (+) | 75 | Hypothetical protein | Unknown | – | – |
| 15 | 14,379–14,981 (+) | 200 | IS607-family serine recombinase/transposase | Mobile element | *Gloeothece citriformis* PCC 7424 (53%) | – |
| 16 | 15,049–16,161 (+) | 370 | TnpB-family transposase (IS605 OrfB) | Mobile element | *Lyngbya* sp. PCC 8106 (57%) | – |
| 17 | 16,735–17,694 (+) | 319 | TnpB, IS200/IS605 family, partial[b] | Mobile element | *Crinalium epipsammum* PCC 9333 (68%) | – |
| 18 | 17,684–17,992 (+) | 102 | TnpB, IS200/IS605 family, C-terminal fragment[b] | Mobile element | *Fischerella thermalis* PCC 7521 (60%) | – |
| 19 | 18,022–18,270 (+) | 82 | Hypothetical protein[a] | Unknown | – | – |

Gene coordinates refer to the linear contig sequences; gene numbering and coordinates follow geNomad v1.13.0 (11) (gene identifiers ceCf_candidate_41kb_N and ceCf_candidate_18kb_N in the deposited file in Zenodo; see Data, Materials, and Software Availability in the main text). Annotations combine NCBI CD-Search against the Conserved Domain Database (12) and eggNOG-mapper v2.1.13 (13); the closest eggNOG ortholog is the best-scoring eggNOG seed ortholog, with its amino-acid identity; former *Cyanothece* strains are listed under their current genera (*Crocosphaera*, *Gloeothece* and *Rippkaea*). geNomad marker gives the specificity class of the geNomad marker matched by the gene (first letter, the sequence class with which the marker is most strongly associated: C, chromosome; P, plasmid; V, virus); geNomad detected no plasmid hallmark, conjugation or antimicrobial-resistance genes on either contig. Junction-spanning reads are Nanopore reads aligned with minimap2 (6) (MAPQ ≥ 20) that cover ≥1 kb on both sides of the circularization junction; 211 such reads span the chromosome junction. Read depth is the Unicycler (10) depth relative to the chromosome.

[a] May continue across the circularization junction: gene 1 lacks a start codon at the contig start, and gene 19 ends at the contig end.

[b] Adjacent fragments probably derived from a single disrupted transposase gene.

[c] Fragment covering ~19% of the closest relaxase sequence; probably non-functional.

[d] Nif11-like leader-peptide domain; not a component of nitrogenase.
